# Settlement expansion around *Pteropus medius* roosts in Bangladesh tracks the regional baseline: a matched-control analysis of land-cover change and Nipah virus spillover risk

**DOI:** 10.64898/2026.12.15.774401

**Authors:** Johnny A. Uelmen, Chloe Tobin-Dowland, Madison Griepentrog, Arianna Barbosa, Simrik Bhandari, Sazeda Akter, Samir Das, Zsófia Lanszki, Shahneaz Ali Khan, Abdulla Al Mamun Bhuyan, Mahbubur Rahman, Sharmin Chowdhury, Md. Jahidul Kabir, Md Nurul Islam, Gábor Kemenesi, Mahmudur Rahman, Nitish Debnath

## Abstract

1. Land-cover change around bat roosts is widely invoked as a driver of Nipah virus spillover in Bangladesh, where Indian flying foxes *Pteropus medius* contaminate date palm sap that people drink raw. Testing that claim requires comparing landscapes around roosts with comparable landscapes without roosts.
2. We measured land cover from 2017 to 2024 in disjoint rings at 0–5, 5–10 and 10–15 km around 14 roosts (13 analysis units) and 52 matched villages without roosts, matched on the drivers of settlement growth rather than its baseline extent. We estimated the roost-minus-control difference in annual trend by randomization inference within matched sets, repeated every test with covariance adjustment, and replicated the analysis on three global land-cover products.
3. Built-up cover increased at all 13 roost units in every ring (21.0% to 33.3% within 5 km; *P* = 0.0002), but it also increased at all 52 control villages (*P* < 10⁻^15^), at similar rates. The roost-minus-control difference was indistinguishable from zero in all nine product × ring tests, before (*P* = 0.68–0.94) and after (*P* = 0.46–0.86) covariance adjustment; on the primary product, the 95% confidence interval excluded a roost-specific excess larger than about 0.4 percentage points per year. Change did not vary with distance from the roost (*P* = 0.99).
4. The open-water negative control was null after adjustment; short vegetation was not. Tree-cover trends disagreed in sign between 30-m and 10-m products, consistent with under-detection of homestead groves at coarse resolution. Roost neighborhoods had recorded more human cases than control neighborhoods (median 6.4 versus 0.9 expected cases within 15 km), but built-up level and trend did not vary with case history (*P* ≥ 0.31).
5. *Synthesis and applications.* Settlement is expanding rapidly around Bangladeshi flying-fox roosts, but not faster than around comparable villages without roosts; these data suggest encroachment is regional, not roost-specific. To prevent human Nipah cases, these data do not support targeting the fastest-changing colonies; future work should instead focus on the sap-harvest interface, identifying where colonies and households coincide. Landscape studies of spillover should compare reservoir sites against matched controls before attributing change to the host.

## 1 INTRODUCTION

Nipah virus (*Henipavirus nipahense*) is a highly pathogenic paramyxovirus in humans with case fatality commonly exceeding 70% and no licensed vaccine or therapeutic (Luby, 2013; Duprex & Dutch, 2023). Bangladesh has reported near-annual outbreaks since 2001, concentrated in a set of west and central districts known informally as the “Nipah belt” (Luby et al., 2009; Hegde et al., 2016). The dominant primary route is consumption of raw date palm sap contaminated by Indian flying fox *Pteropus medius* saliva, urine, or feces during overnight collection (Luby et al., 2006; Nahar et al., 2017), with person-to-person transmission accounting for a substantial share of cases (Gurley et al., 2007; Nikolay et al., 2019). *Pteropus medius* is the current name for the taxon formerly called *P. giganteus* (Mlíkovský, 2012).

Because sap is harvested from trees within and beside homesteads, spillover occurs in co-located landscapes. *Pteropus medius* roosts in large-diameter trees in villages and along water bodies rather than in continuous forest, and roost selection is shaped by landscape composition and configuration (Hahn, Epstein, et al., 2014; Hahn, Gurley, et al., 2014; Kumar & Elangovan, 2019). McKee et al. (2021) synthesized this literature into a framework in which agricultural and settlement expansion progressively increases bat–human contact. The wider spillover literature supplies a mechanism: in the Hendra virus system, loss of winter-flowering foraging habitat drives flying foxes into small, agriculturally embedded roosts, elevates nutritional stress, and increases viral excretion (Plowright et al., 2015; Becker et al., 2022; Eby et al., 2023; Baranowski & Bharti, 2023). Land conversion and urbanization are leading proximate drivers of zoonotic emergence globally (Jones et al., 2008; Plowright et al., 2017; Faust et al., 2018; Gibb et al., 2020), and protecting bat habitat has been explicitly proposed as a pandemic prevention strategy (Plowright et al., 2024).

That literature makes a comparative claim: landscapes around reservoir roosts are changing in ways that increase contact. Testing it requires a comparison. Bangladesh has among the highest rural population densities on Earth and is urbanizing rapidly (Streatfield & Karar, 2008; World Bank, 2025), with simultaneous cropland loss and built-up expansion across essentially all of the lowland interior (Xu et al., 2020; Rana & Sarkar, 2021; Biswas et al., 2023). In such a setting, any set of locations will show built-up expansion over an eight-year window, so a study that measures only roost neighborhoods will report encroachment whether or not the change is specific to roosts. An earlier descriptive analysis of the roosts studied here found that built-up cover increased at every roost without exception and interpreted this as encroachment on colonies.

We therefore asked: (i) what is the direction and magnitude of land-cover change around Bangladeshi *P. medius* roosts; (ii) does that change exceed change at comparable villages without roosts — the counterfactual question and our principal contribution; (iii) is the answer robust to the choice of land-cover product; and (iv) how much depends on artifacts of zonal extraction? We report a null result for question (ii) and argue that it is informative, because it points to regional rather than roost-specific drivers of increasing bat–human contact.

## 2 MATERIALS AND METHODS

### 2.1 Study area and roost units

Fourteen *P. medius* roost trees were georeferenced during field surveys conducted in 2025, spanning two geographically distinct clusters: a northwestern cluster in Naogaon and Rajshahi districts (24.37–25.02° N, 88.56–88.81° E) and a south-central cluster in Faridpur district (23.49–23.61° N, 89.83–89.87° E). Positions were cross-checked against thermal-drone flight centroids (all within 200 m; median 26 m). Roost markers in Fig. 1 are rounded to 0.02° (∼2 km) to protect colonies; analyses use full-precision coordinates.

**Figure 1.**
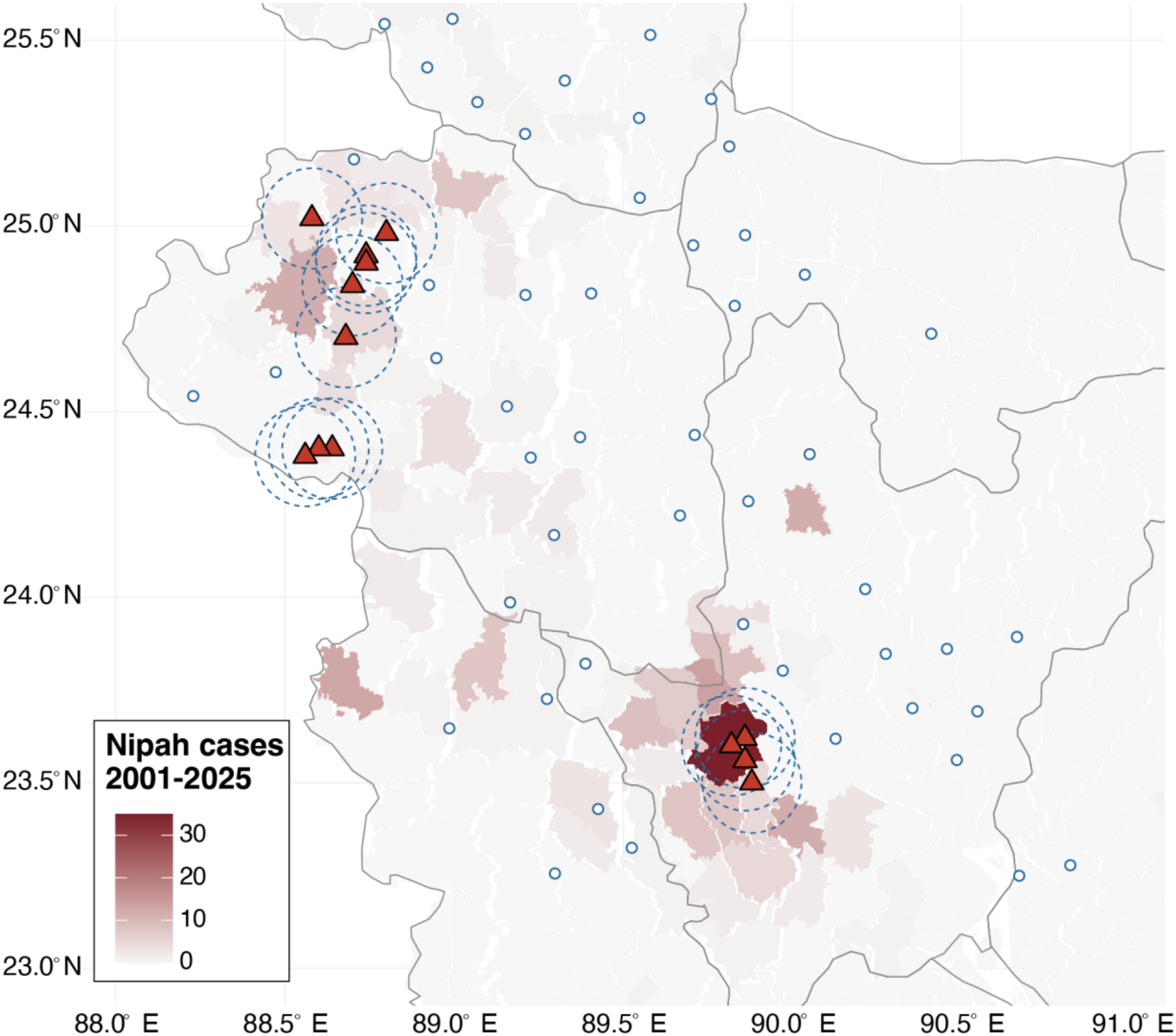
Study area in the Bangladeshi Nipah belt. Red triangles mark the 13 *Pteropus medius* roost units that entered the matched analysis; a gray triangle (largely hidden at this scale) marks roost R10, which lies 517 m from R11 and was merged with it into one unit. Open blue circles are the 52 matched control villages, each ≥15 km from every roost, and dashed blue circles are the 15-km analysis zones around each roost unit. Shading shows cumulative laboratory-confirmed and epidemiologically linked Nipah cases by upazila, 2001–2025 (321 of 347 cases that could be placed in an upazila); gray lines are division boundaries (geoBoundaries). Roost markers are rounded to 0.02° (∼2 km) to protect colonies from disturbance; all analyses used full-precision coordinates.

Concentric 5-, 10- and 15-km buffers were converted to disjoint annuli (0–5, 5–10 and 10–15 km) before any distance inference, because nested buffers re-count the inner zone and can produce a spurious distance signal. In an Albers equal-area projection, every annulus fell within 0.01% of its ideal area. Roosts R10 and R11 lie 517 m apart and their 0–5 km rings overlap by 93%, so they were merged, giving 13 analysis units representing all 14 roosts. Eleven pairs of these units still have overlapping 0–5 km rings, six of them by 33–71% (Table S10). All inference is conducted within matched sets, and the primary test was repeated on nine units sharing less than 5% of any ring and on means of five spatial clusters (Section 3.2).

### 2.2 Land-cover products and the coverage criterion

We replicated the analysis on three products that differ in sensor, classifier and compositing (Table 1).

**Table 1.** Land-cover products used in the analysis.

| Product | Sensor | Resolution | Years | Compositing | Role |
|---|---|---|---|---|---|
| GLAD GLCLU v2 (Potapov et al., 2022) | Landsat | 30 m | 2000, 2005, 2010, 2015, 2020 | Annual composite | Long-window replicate; supplies the 2000–2015 pre-period; the only sensor-independent series |
| Google Dynamic World (Brown et al., 2022) | Sentinel-2 | 10 m | 2017–2024 (annual mode) | Per-scene, composited here | Matches the original descriptive analysis |
| Esri/Impact Observatory Annual LULC (Karra et al., 2021) | Sentinel-2 | 10 m | 2017–2024 | Annual composite | Primary; gap-free by construction |

The more important difference between products is the compositing method rather than resolution: products that classify an annual composite are spatially complete by construction, whereas products that classify individual cloud-masked scenes can return a partially observed zone. Esri/Impact Observatory (hereafter Esri/IO) is primary on these grounds and because it outperforms Dynamic World in independent validation (75% versus 72% overall accuracy; Xu et al., 2024). For every zone-year we computed realized coverage — observed classified area divided by true annulus area — and treated any shortfall in an annual-composite product as an extraction error rather than a property of the landscape. All 1,560 Esri/IO zone-years (65 sites × three rings × 8 years) returned coverage of 0.9995–1.0035, and all 1,560 Dynamic World zone-years exceeded 60%. Esri/IO tiles span two UTM zones, so zones were reprojected into each tile’s own coordinate system and pixel counts summed across tiles rather than mosaicked (Appendix S1).

### 2.3 Matched controls

Control candidates were OpenStreetMap village and hamlet points: 2,904 settlements in 43 donor districts lying ≥15 km from every roost. *Pteropus medius* selectively occupies village landscapes (Hahn, Epstein, et al., 2014), so the counterfactual is “a village like this one, but with no known roost”; a systematic grid was rejected because its nodes fall in farmland with almost no common support with roosts (Appendix S1).

Sites were matched on the causes of built-up growth rather than its accumulated level: the 2000–2015 Global Human Settlement Layer built-up growth rate, baseline cropland and tree fraction, elevation, population density, and buffer-mean distance to perennial water (JRC Global Surface Water occurrence ≥75%) and to paved road (OpenStreetMap). Baseline built-up level was deliberately not matched on, because matching on the pre-period level of the outcome induces regression-to-the-mean bias that here would inflate the roost-minus-control contrast (Daw & Hatfield, 2018; Ryan et al., 2018). Distances were averaged over the 5-km covariate buffer because point-to-feature distances track point-placement conventions (roost tree versus village label) rather than road provision (Appendix S1).

Matching was exact within a stratum, greedy on Mahalanobis distance with a caliper of 3.0, without replacement, with *k* = 5 controls per roost and ≥15 km separation between accepted controls. A district × urban-core stratum proved incompatible with the separation rule, leaving 0–4 candidates within the caliper per roost, although every roost had 78–1,421 candidates within Mahalanobis distance 3 when the stratum was ignored (Fig. 4, Table S2). Strata were therefore coarsened (district, then agro-ecological zone, then urban-core alone) until a level yielded at least *k* candidates passing both caliper and separation, with roosts processed most-constrained-first. Seven sets were matched within agro-ecological zone × urban-core and six within urban-core alone; none at district level. This yielded 52 controls across 13 sets (range 1–5 per set; Table S3). The balance was incomplete. Baseline built-up imbalance fell only from |SMD| 0.98 to 0.46 (2015 built-up fraction 5.1% at roosts versus 3.6% at controls); two of seven enforced covariates reached |SMD| < 0.10, and pre-period growth (0.86 → 0.57) and distance to water (0.79 → 0.60) remained imbalanced (Fig. 3, Table S1). Residual imbalance in pre-period growth would favor faster growth at roosts, whereas imbalance in baseline level would act in the opposite direction through regression to the mean; because neither can be assumed to dominate, we repeated every test with covariance adjustment (Section 2.4).

**Figure 2.**
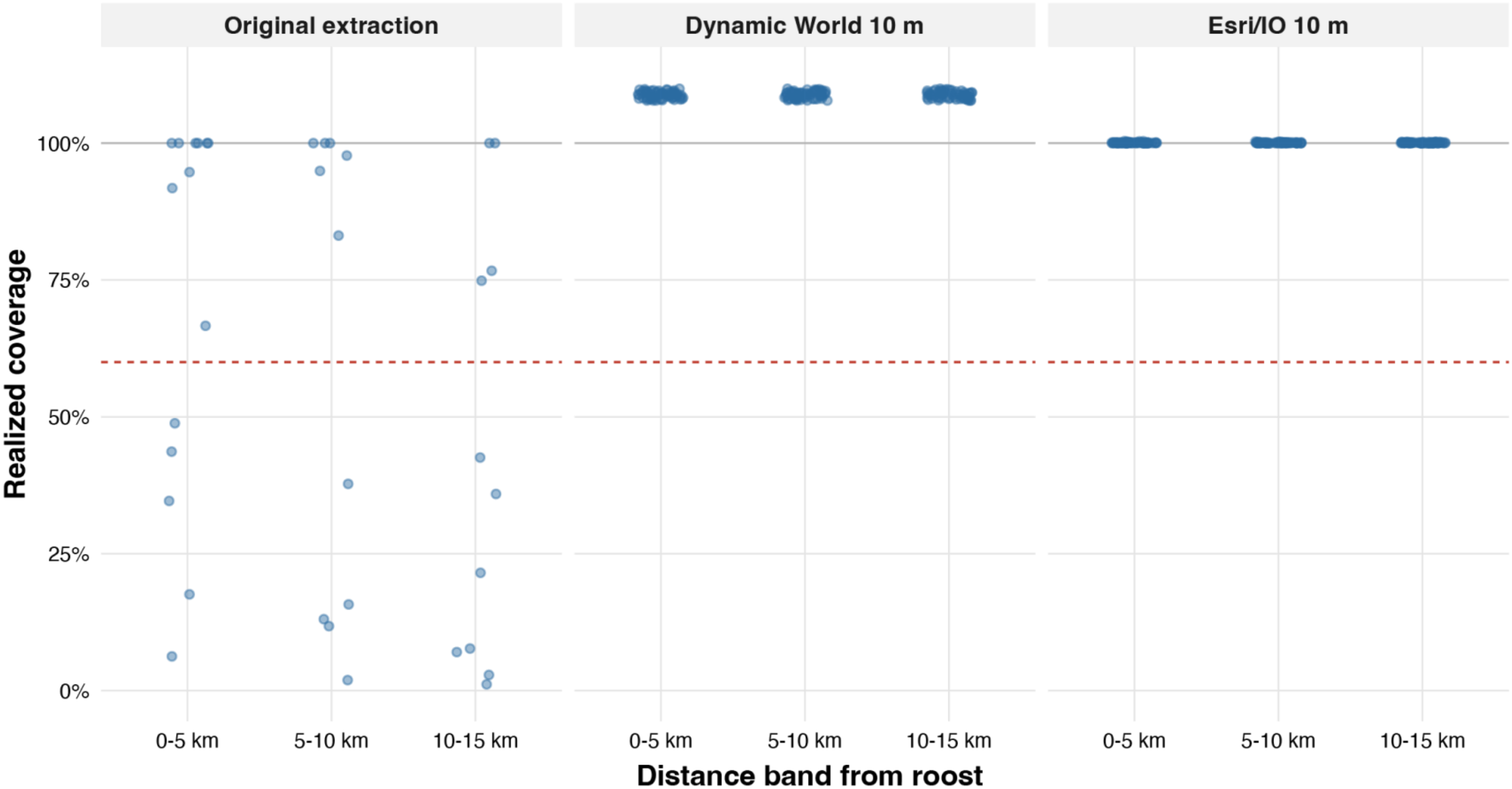
Realized coverage (observed classified area divided by true ring area) for every zone-year, by distance ring, in the original descriptive extraction (left; scene mosaic clipped to the national border), Dynamic World (center; annual mode composite) and Esri/Impact Observatory (right; annual composite with its four MGRS tiles accumulated before zonal statistics). Points are jittered horizontally; the red dashed line marks the 60% coverage criterion. The original extraction lost up to 99% of a ring and more with distance from the roost, a pattern that would produce a spurious distance gradient. Both annual-composite products are complete for every zone-year; Dynamic World ratios lie slightly above 100% (1.08–1.10), reflecting pixel-area estimation in the export rather than additional area.

**Figure 3.**
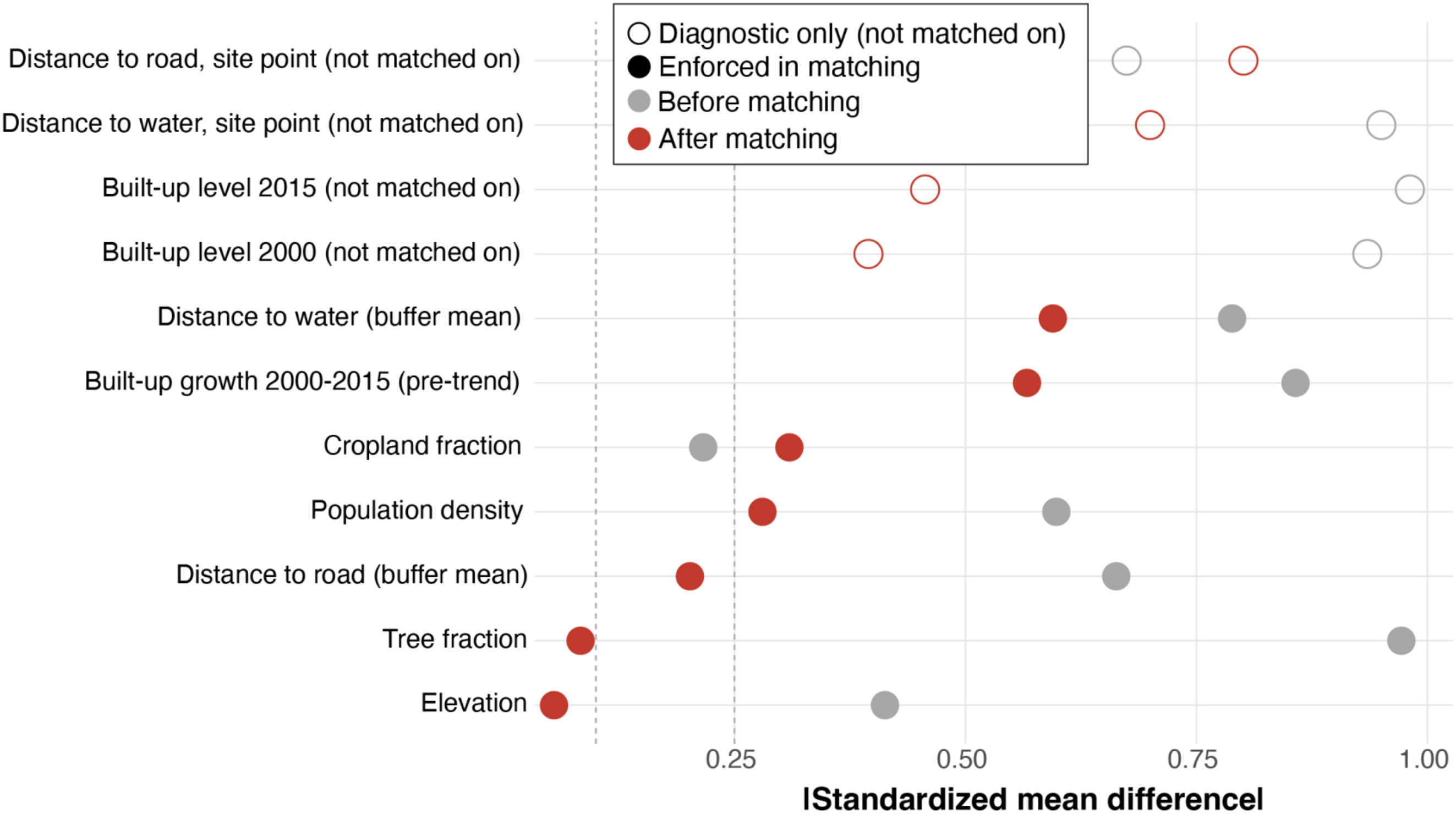
Covariate balance between the 13 roost units and their 52 matched controls, shown as the absolute standardized mean difference before (gray) and after (red) matching. Filled symbols are covariates enforced in the Mahalanobis matching distance; open symbols are diagnostics that were deliberately not matched on: baseline built-up level (2000 and 2015), excluded to avoid regression-to-the-mean bias, and road and water distances measured from the site point, which reflect point-placement conventions. Dotted lines mark |SMD| = 0.10 and 0.25. Two of seven enforced covariates fell below 0.10; the residual imbalance was addressed by covariance adjustment (Table S4).

**Figure 4.**
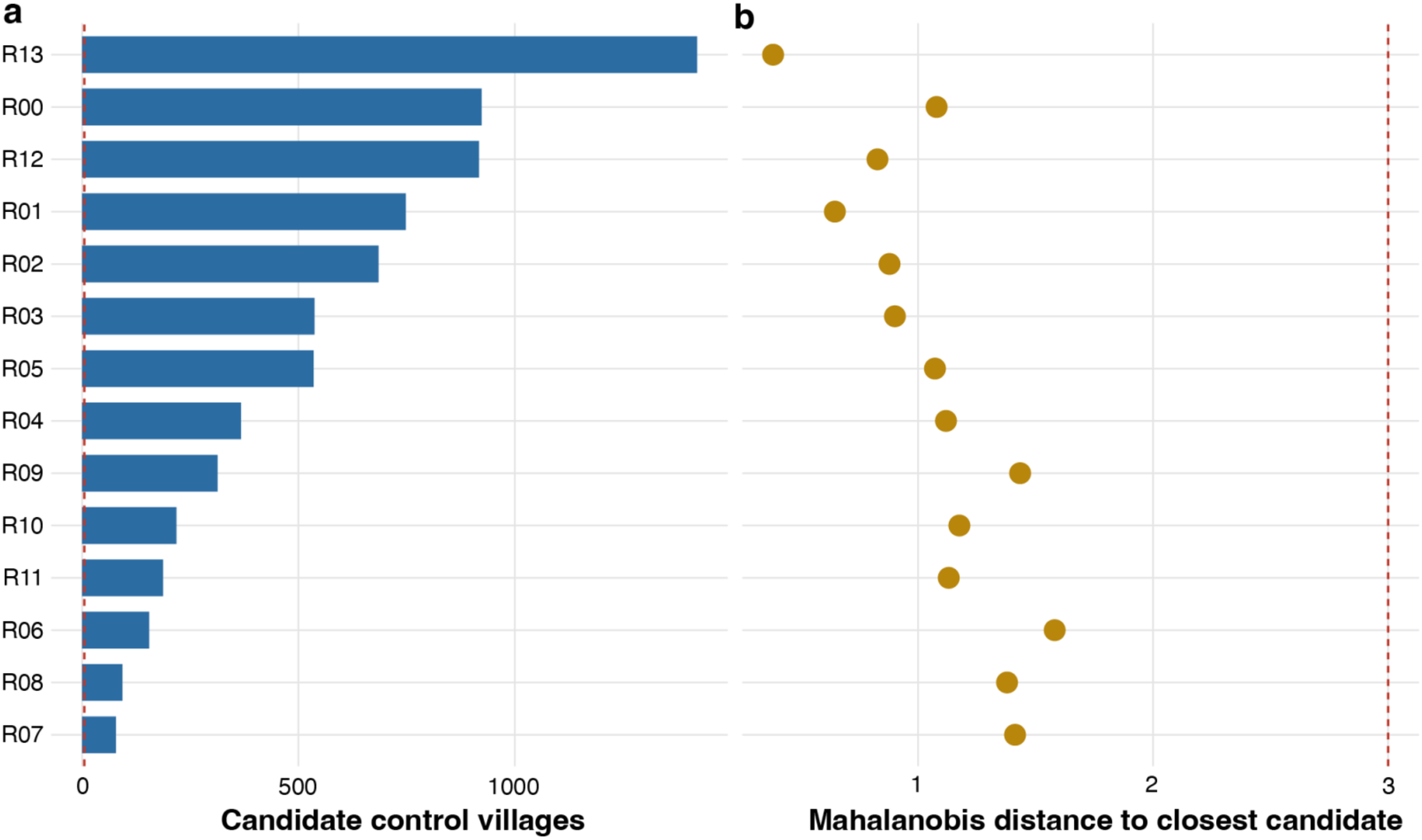
Common-support diagnostic, computed before matching and ignoring the exact stratum, caliper and 15-km separation rule. (a) Number of candidate control villages within Mahalanobis distance 3 of each roost; the red dashed line marks the five controls required per roost. (b) Mahalanobis distance from each roost to its single closest candidate; the red dashed line marks the caliper (3.0). Every roost had ample comparable villages (78–1,421) and a close match (0.38–1.58), so the binding constraint during matching was the exact stratum, not common support.

**Figure 5.**
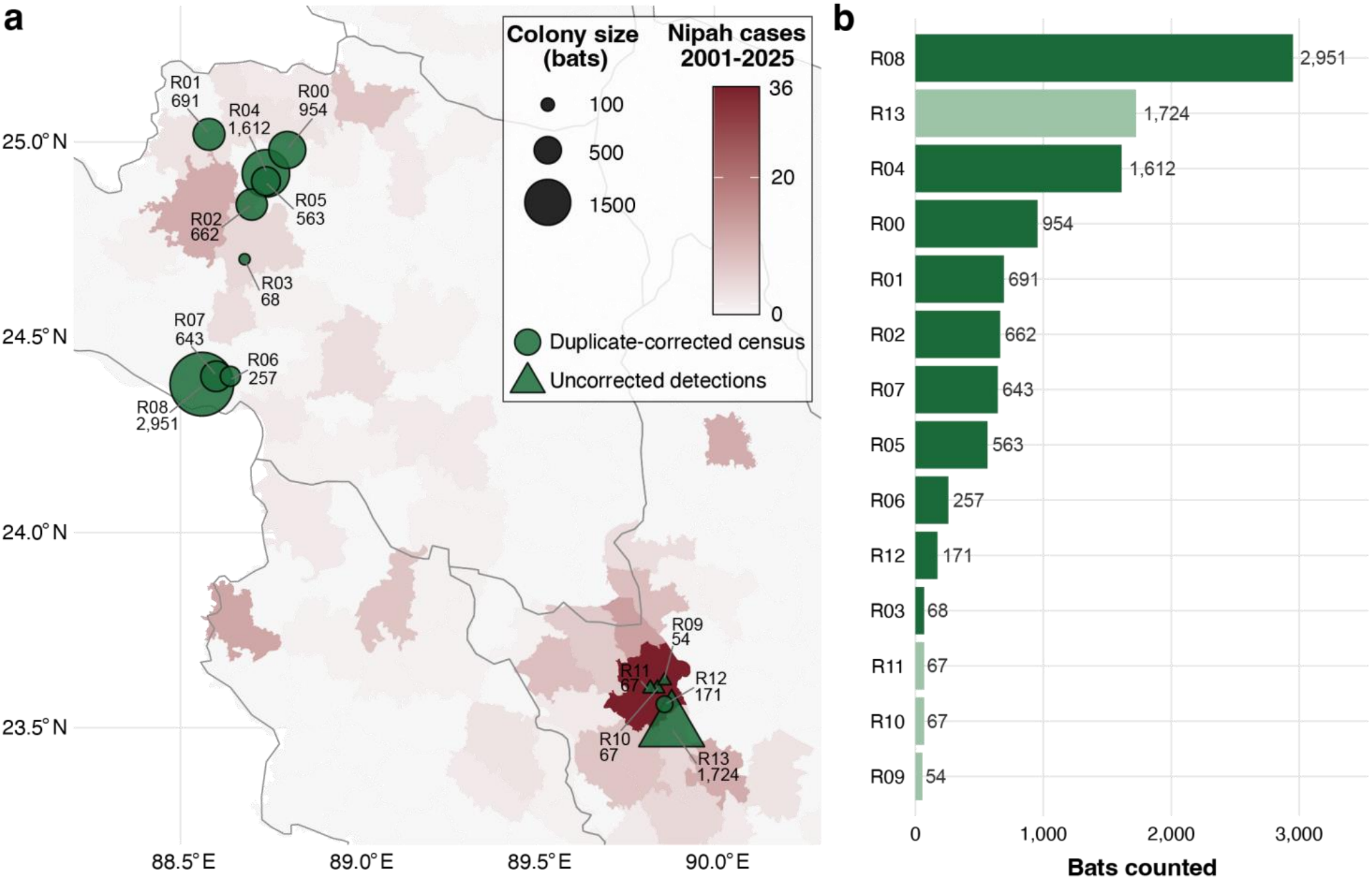
Thermal-drone colony counts at all 14 roosts, August 2025. (a) Colony location and size over cumulative Nipah cases by upazila, 2001–2025; symbol area is proportional to bats counted, and labels give the roost and its count. Circles are duplicate-corrected censuses (*n* = 10) and triangles are uncorrected detections (*n* = 4), which are upper bounds and are not pooled with censused values. R10 and R11, 517 m apart, were covered by a single flight and share one count. Locations are rounded to 0.02°. (b) Colonies ranked by size; dark bars are censuses and pale bars uncorrected detections. Colony size spans 54 to 2,951 bats (median 603).

### 2.4 Estimand and inference

For each site and ring, we fitted an ordinary least squares slope of logit-transformed class proportion on year. For each matched set *s*, *D*ₛ = slope(roost) − mean slope(matched controls), and the effect is the mean of *D*ₛ across sets: excess annual logit-scale change at roosts relative to comparable villages. Because roosts were roosts throughout the window, there is no treatment onset, parallel trends are untestable (Roth, 2022; Rambachan & Roth, 2023), and we call the estimand a matched-control differential trend rather than a difference-in-differences. With 13 sets, cluster-robust and mixed-model Wald tests are anticonservative (Bertrand et al., 2004; Cameron et al., 2008; MacKinnon & Webb, 2018). Under the sharp null, the roost label is exchangeable within a set, so we used Fisher randomization inference: we permuted the label independently within each set 20,000 times and recomputed the studentized mean of *D*ₛ, because the unstudentized statistic is unreliable when sets are heterogeneous (MacKinnon & Webb, 2020). We obtained confidence intervals by inverting the test, and an exact sign test on the 13 set contrasts provided assumption-free corroboration (13/13 concordant gives *P* = 0.0002; 9/13 gives *P* = 0.27).

For covariance adjustment (Rosenbaum, 2002), each site’s slope was regressed on the six covariates whose |SMD| remained ≥0.10 (pre-period growth, baseline cropland, distance to water and to road, population density and baseline built-up fraction, standardized) with matched-set fixed effects, fitted to all sites without the roost indicator. Because the coefficients do not depend on which set member is the roost, the residuals remain exchangeable under the sharp null, and we applied the same permutation test, interval, and sign test. As a sensitivity analysis, we applied the bias-corrected matching estimator of Abadie and Imbens (2011), fitting the outcome model to controls only (Table S4).

Descriptively, each arm and ring was summarized by per-site slopes of class proportion on year (percentage points per year) and an exact sign test; slopes rather than endpoint differences were used because single-year steps in the Esri/IO series would otherwise dominate. Variation with distance was tested in the roost arm with a linear mixed model of logit proportion on year × ring, with a random intercept and slope per unit (joint *F*-test of the interactions). Open water and short vegetation were prespecified as negative controls: no mechanism links either to a bat colony. With 13 sets, a paired design has 80% power only for effects of about 0.85 standard deviations of the between-set contrast; we report intervals rather than post hoc power (Hoenig & Heisey, 2001).

### 2.5 Colony counts and ancillary layers

An August 2025 thermal-drone campaign (DJI Matrice 4T; DJI, Shenzhen, China) surveyed all 14 roosts. Bats were detected in paired thermal and RGB video with a supervised object-detection workflow and tracked across frames. Counts were restricted to bats first seen on the first orbit wherever laps could be resolved (10 roosts); the remaining four are uncorrected detections, treated as upper bounds and not pooled with census values. We combined repeat surveys by maximum, and assigned flights to roosts within 600 m, a threshold set by orbit geometry (Appendix S1). We also mapped 259 date palm sap-harvest waypoints with drone imaging (Appendix S1).

### 2.6 Human case history

To examine whether land cover was related to human cases, we linked a national line list of 347 Nipah cases (2001–2025) to all 65 sites. Cases are located only to upazila (subdistrict; median 238 km^2^), so a site’s neighborhood was its 15-km disc. We placed 321 cases in 85 upazilas, using independently compiled police-station coordinates, and allocated them to discs by population-weighted areal interpolation, yielding expected cases within 15 km of each site per year (Appendix S1). We analyzed case history as log₂(1 + expected cases) or as an indicator of at least one expected case. We (i) compared case history between roost units and matched controls by randomization inference; (ii) related land-cover level and trend to case history across sites, within matched sets for controls; (iii) tested whether set-level differential trends varied with the roost’s case history; and (iv) regressed change in each class over each GLAD five-year interval (2000–2020) on cases in the same interval, with site and period fixed effects and period labels permuted within site. These comparisons were added after the matched-control analysis was complete and are exploratory and unadjusted for multiplicity.

### 2.7 Fieldwork permits and ethics

Roost work was observational: no bats were captured, handled or sampled for this study, and roost trees were approached only as far as was needed to georeference them. Field research on *P. medius* roosts was authorized by the Bangladesh Forest Department, Wildlife and Nature Conservation Circle (Office of the Conservator of Forests, Dhaka; memorandum no. 22.01.0000.000.101.23.0018.23.1246, 13 July 2025), issued to the Bangladeshi partner institution for Nipah virus research on Indian flying foxes in Rajbari, Faridpur, Naogaon, Rajshahi, Natore, Bogura and Dhaka districts from July to December 2025. The permit requires compliance with the Forest Act 1927 and the Wildlife (Conservation and Security) Act 2012, prohibits any harm to forests or wildlife, and places fieldwork under the oversight of the divisional forest officers. Drone flights were flown under an application to the Civil Aviation Authority of Bangladesh (Flight Safety and Regulations Directorate) for a Special Flight Operations Certificate covering research survey flights of a 1.2-kg DJI Matrice 4T from 5 to 21 August 2025, submitted on 29 July 2025 with an institutional support letter from the host university. The application restricted operations to daylight hours (08:00–18:00) with no payload, an insured airframe, and two members of the research team present at every flight. Flights were brief orbits around individual roost trees (orbit radii from tens of meters to 143 m; Appendix S1).

### 2.8 Software

Analyses used R 4.3.1 (R Core Team, 2023) with terra, sf, exactextractr, data.table and nlme. Earth Engine was used only to export Dynamic World composition; all other sources were downloaded directly from their public archives, and the complete analysis code, including design specifications that were evaluated but not used, is archived (see Data availability statement).

## 3 RESULTS

### 3.1 Built-up cover expanded around every roost, and around every control

Built-up cover increased between 2017 and 2024 at all 13 roost units in each ring (exact sign test *P* = 0.0002 per ring; Table 2, Fig. 6): from 21.0% to 33.3% within 5 km (median +1.55 percentage points per year), 10.2% to 18.9% at 5–10 km (+1.06) and 9.1% to 17.4% at 10–15 km (+1.12). Over the same period, built-up cover increased in all 52 control villages in every ring (*P* < 10⁻^15^), with medians of +1.37, +1.17, and +1.03 percentage points per year (Fig. 7). The arms differ in level rather than trend. Roost units are more built-up than controls within 5 km (21.0% versus 17.3% in 2017), but less built-up at 5–10 and 10–15 km (10.2% and 9.1% versus 14.9% and 13.5%): roosts occupy locally built-up villages within comparatively agricultural hinterlands. A study of the roost arm alone would report that built-up cover increased at every roost (*P* = 0.0002). This is correct, but it reflects change across the region rather than around roosts, because the control arm, with four times as many sites, shows the same increase.

**Figure 6.**
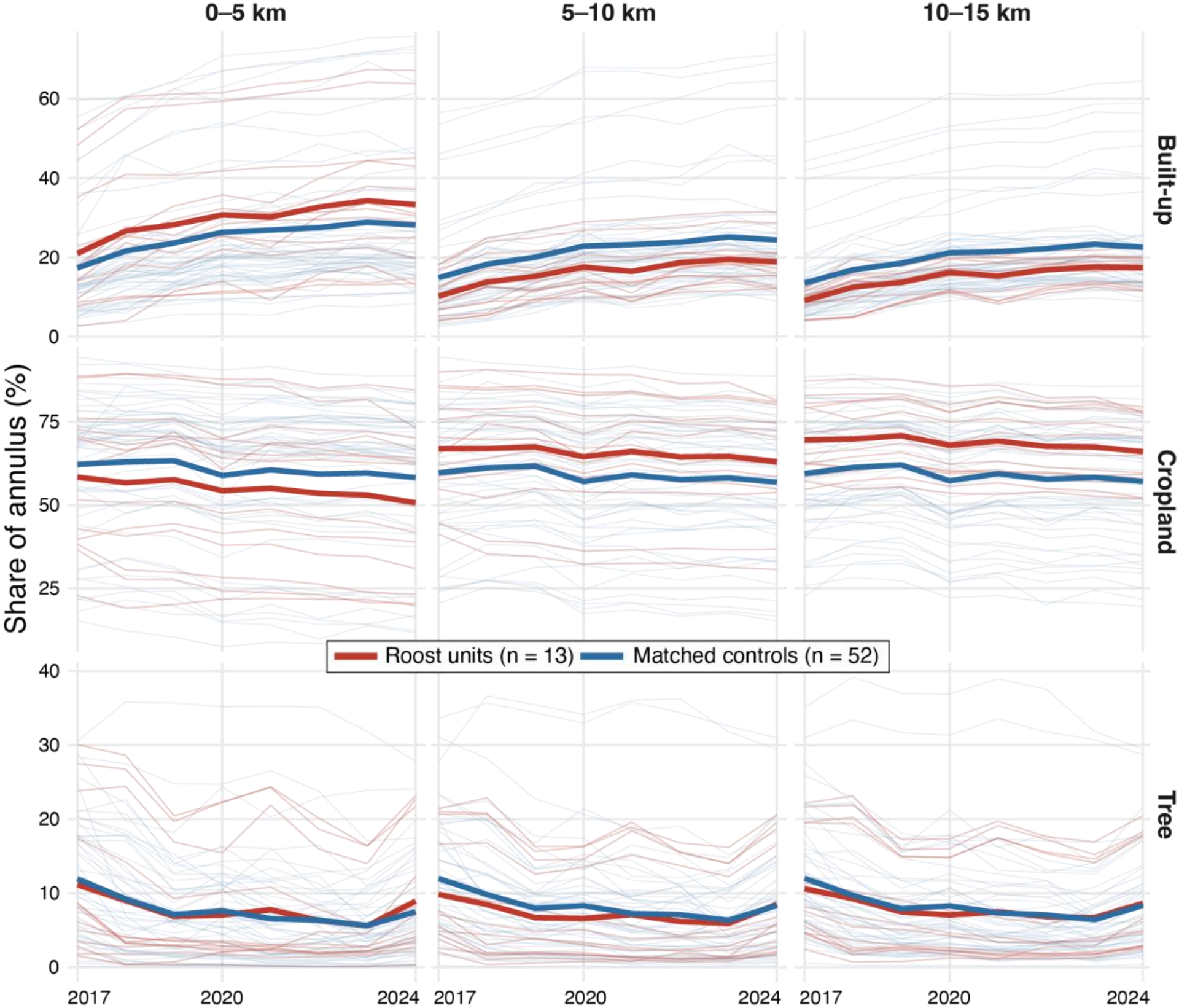
Built-up, cropland and tree cover, as a percentage of ring area, in each disjoint distance ring (0–5, 5–10 and 10–15 km) from 2017 to 2024 (Esri/Impact Observatory, 10 m). Thin lines are individual roost units (red; *n* = 13) and matched control villages (blue; *n* = 52); thick lines are arm means. Built-up cover rises at every site in every ring in both arms at similar rates. The arms differ in level (roost units are more built-up than controls within 5 km and less built-up beyond it), not in trend. Vertical scales differ between land-cover classes.

**Figure 7.**
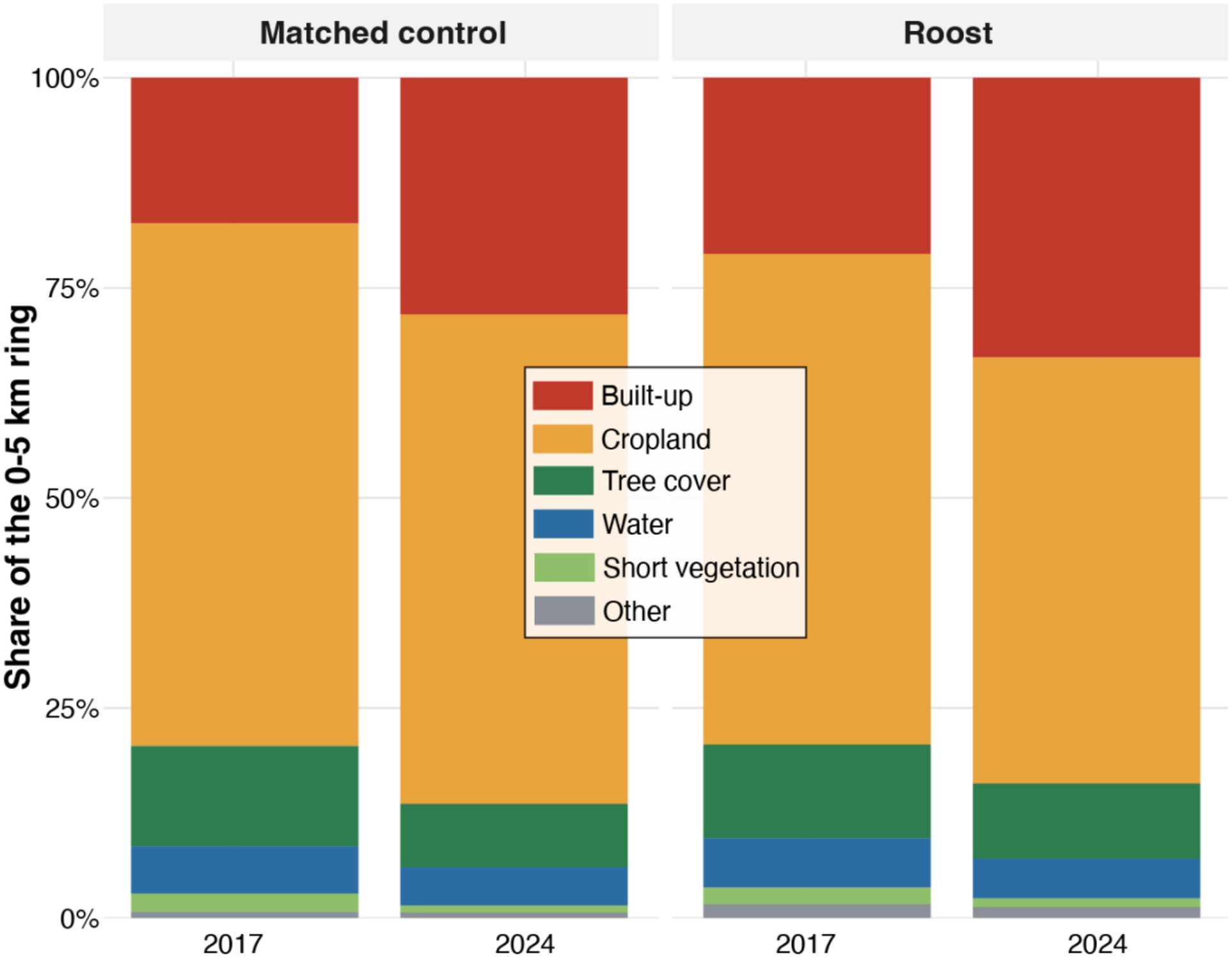
Mean land-cover composition of the 0–5 km ring in 2017 and 2024 for matched control villages (left) and roost units (right) (Esri/Impact Observatory, 10 m). ‘Other’ includes bare ground. Both arms show the same shift from cropland and tree cover toward built-up cover.

**Table 2.** Built-up cover in each disjoint ring, Esri/IO 10-m Annual LULC, 2017–2024. Trends are per-site ordinary least squares slopes; sign tests are exact and two-sided. Every class, ring, and arm on both 10-m products is in Table S6.

| Ring | Arm | *n* | Built-up 2017 | Built-up 2024 | Median pp per year (range) | Increasing | Sign test |
|---|---|---|---|---|---|---|---|
| 0–5 km | Roost units | 13 | 21.0% | 33.3% | +1.55 (+0.77 to +2.95) | 13/13 | *P* = 0.0002 |
| 0–5 km | Matched controls | 52 | 17.3% | 28.2% | +1.37 (+0.52 to +3.97) | 52/52 | *P* < 10<sup>−15</sup> |
| 5–10 km | Roost units | 13 | 10.2% | 18.9% | +1.06 (+0.67 to +1.78) | 13/13 | *P* = 0.0002 |
| 5–10 km | Matched controls | 52 | 14.9% | 24.4% | +1.17 (+0.56 to +2.70) | 52/52 | *P* < 10<sup>−15</sup> |
| 10–15 km | Roost units | 13 | 9.1% | 17.4% | +1.12 (+0.78 to +1.66) | 13/13 | *P* = 0.0002 |
| 10–15 km | Matched controls | 52 | 13.5% | 22.5% | +1.03 (+0.48 to +3.01) | 52/52 | *P* < 10<sup>−15</sup> |

Within the roost arm, the rate of change did not differ between rings for any class. For built-up cover the year × ring terms were +0.0028 (5–10 km) and +0.0014 (10–15 km) logit units per year relative to 0–5 km (joint *P* = 0.99), against a 0–5 km trend of +0.102 logit per year (*P* < 10⁻^6^); joint *P* ranged from 0.46 to 0.97 for the other classes, and Dynamic World agreed (built-up joint *P* = 0.95; Table S7). Land cover changed similarly across all three rings rather than along a gradient centered on the colony.

### 3.2 The counterfactual is null on three products and two time windows

The roost-minus-control differential trend in built-up cover was indistinguishable from zero in every ring on every product (Table 3, Fig. 8). Before adjustment, the point estimate was negative at 0–5 km on all three products and in seven of nine product × ring combinations, and concordance ranged from four to six of 13 sets — against the 11 or 12 that a roost-specific effect of the size implied by the descriptive result would require. The null reflects a scatter of set contrasts about zero rather than large opposing effects canceling (Fig. 10; per-roost trajectories in Fig. 11).

**Figure 8.**
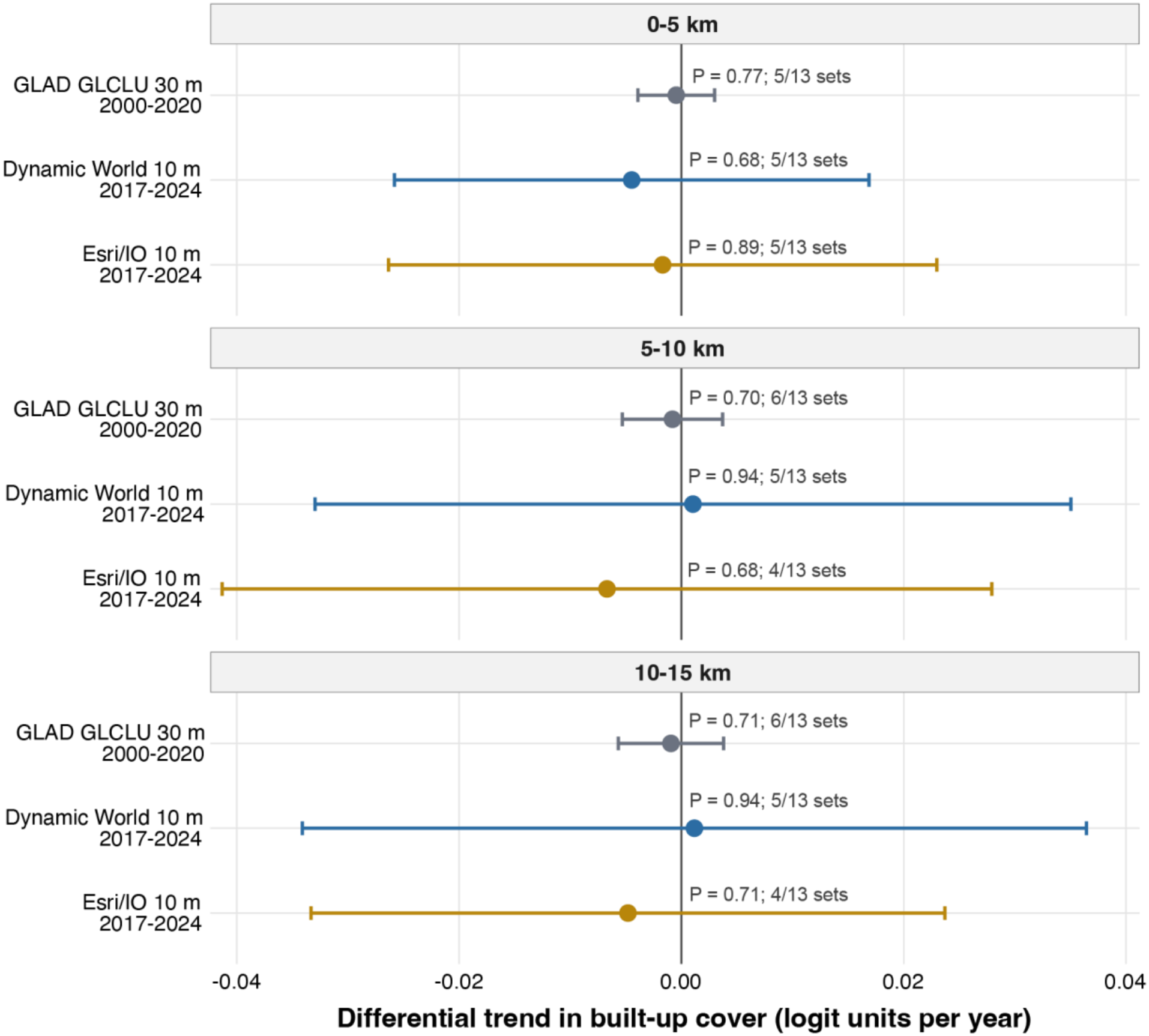
Matched-control differential trend in built-up cover, by product and distance ring (unadjusted). Each estimate is the mean, across 13 matched sets, of the roost’s annual trend in logit-transformed built-up cover minus the mean trend of its matched controls; positive values would indicate faster growth at roosts. Bars are 95% confidence intervals from randomization inference by test inversion. Labels give the two-sided randomization *P*-value (20,000 within-set permutations of the roost label, studentized statistic) and the number of the 13 sets in which the roost exceeded its controls. Every interval contains zero. Covariance-adjusted estimates are in Table S4.

**Figure 9.**
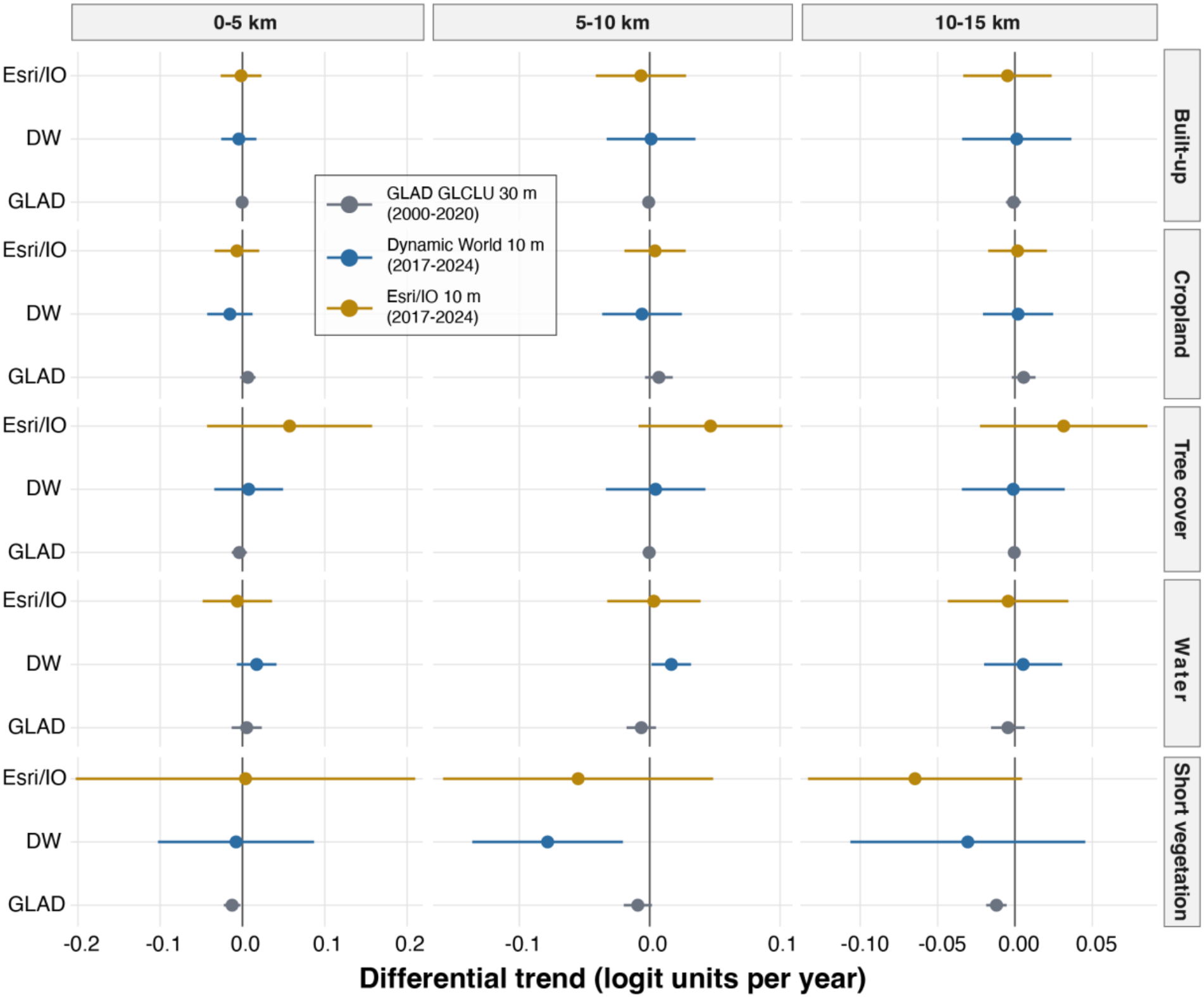
Matched-control differential trend (logit units per year, unadjusted, with 95% randomization confidence intervals) for every land-cover class, distance ring and product. Water and short vegetation were prespecified negative controls. Open water shows one nominal exceedance (Dynamic World, 5–10 km) that does not survive correction for multiple tests; short vegetation fails as a negative control (Section 3.3; Appendix S1). Tree cover is the only class on which the 30-m and 10-m products disagree in sign. Horizontal scales differ between rings. DW, Dynamic World; Esri/IO, Esri/Impact Observatory.

**Figure 10.**
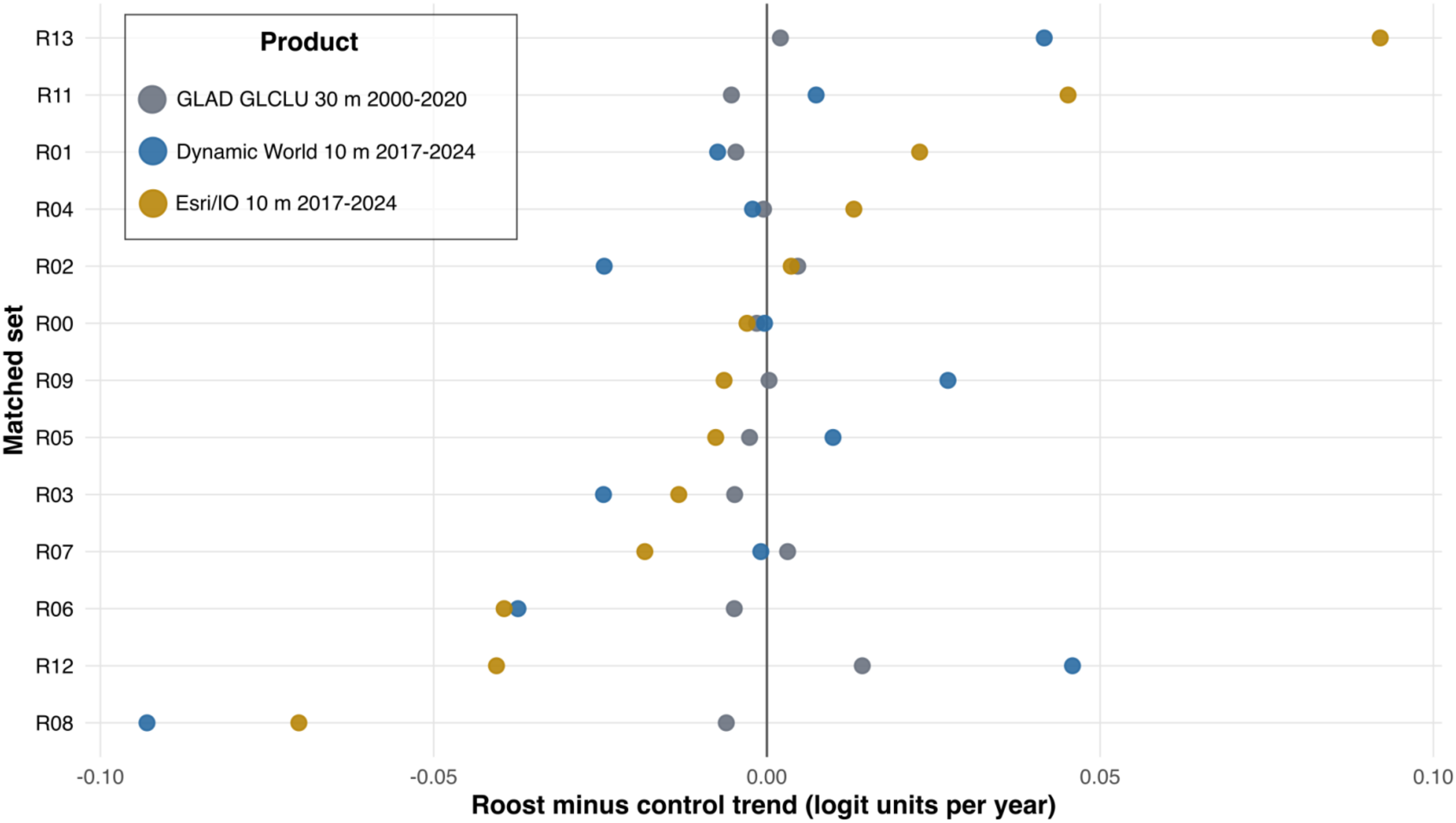
Set-level contrasts in built-up trend within 5 km. For each matched set (rows, labeled by roost unit; R11 represents the merged R10–R11 unit), points show the roost’s annual trend in logit-transformed built-up cover minus the mean trend of its matched controls, on each of the three products. Sets are ordered by the Esri/Impact Observatory estimate. Contrasts scatter on both sides of zero rather than forming large opposing clusters; roost-specific encroachment would shift points systematically to the right.

**Figure 11.**
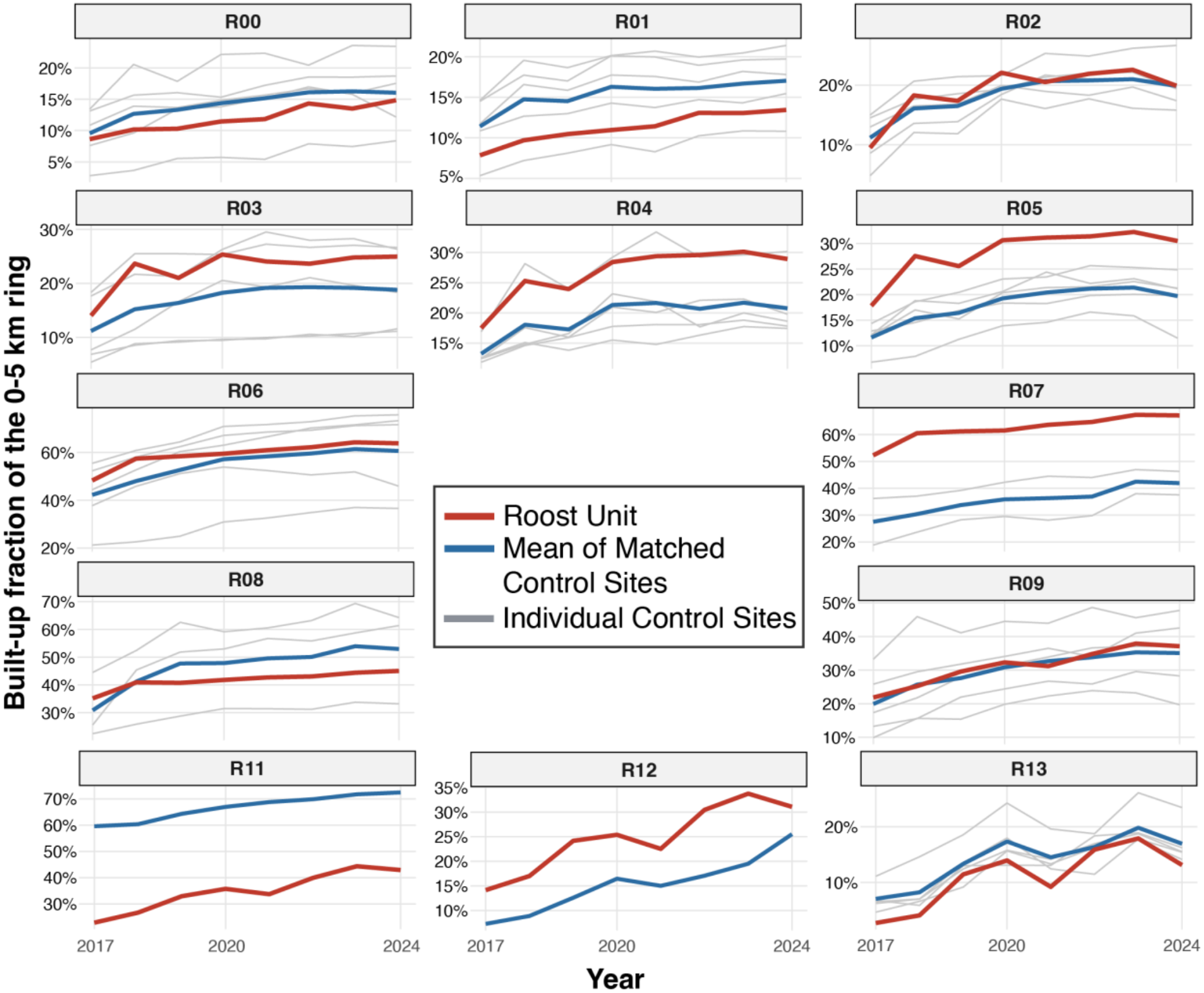
Built-up fraction of the 0–5 km ring from 2017 to 2024 for each matched set: the roost unit (red), the mean of its matched control villages (blue) and individual controls (gray) (Esri/Impact Observatory, 10 m). Sets R11 and R12 each have a single control, so the blue line is that control. Vertical scales are free because absolute levels differ widely between sets, so the analysis compares trends within sets rather than levels across them.

**Table 3.** Matched-control differential trend in built-up cover (13 matched sets), unadjusted. Positive values indicate faster growth at roosts; the primary estimate is in bold. Covariance-adjusted results are in Table S4, and results for every class are in Table S8.

| Product | Ring | Effect (logit per year) | 95% CI | Randomization *P* | Sets concordant |
|---|---|---|---|---|---|
| **Esri/IO 10 m** | **0–5 km** | **−0.0017** | **−0.0264 to +0.0230** | **0.89** | **5/13** |
| Dynamic World 10 m | 0–5 km | −0.0045 | −0.0258 to +0.0169 | 0.68 | 5/13 |
| GLAD GLCLU 30 m | 0–5 km | −0.0005 | −0.0039 to +0.0030 | 0.77 | 5/13 |
| Esri/IO 10 m | 5–10 km | −0.0067 | −0.0413 to +0.0279 | 0.68 | 4/13 |
| Dynamic World 10 m | 5–10 km | +0.0010 | −0.0330 to +0.0350 | 0.94 | 5/13 |
| GLAD GLCLU 30 m | 5–10 km | −0.0008 | −0.0053 to +0.0037 | 0.70 | 6/13 |
| Esri/IO 10 m | 10–15 km | −0.0048 | −0.0333 to +0.0237 | 0.71 | 4/13 |
| Dynamic World 10 m | 10–15 km | +0.0012 | −0.0341 to +0.0364 | 0.94 | 5/13 |
| GLAD GLCLU 30 m | 10–15 km | −0.0009 | −0.0057 to +0.0038 | 0.71 | 6/13 |

Covariance adjustment did not change the conclusion. After adjustment, the built-up differential trend remained null in all nine tests (*P* = 0.46–0.86; Table S4). On Esri/IO the 0–5 km estimate moved from −0.0017 to +0.0049 logit units per year (95% CI −0.0163 to +0.0262; *P* = 0.63; 8 of 13 sets concordant, sign test *P* = 0.58); the adjusted estimates were −0.0054 (−0.0219 to +0.0112; *P* = 0.54) on Dynamic World and −0.0008 (−0.0033 to +0.0017; *P* = 0.50) on GLAD, and the bias-corrected estimator agreed (all *P* ≥ 0.41).

Overlap between roost rings did not change the conclusion. On nine units sharing less than 5% of any 0–5 km ring, the Esri/IO 0–5 km estimate was −0.0001 logit units per year (95% CI −0.0349 to +0.0348; *P* > 0.99) and all nine tests remained null (*P* ≥ 0.21), as they did when contrasts were averaged within the five spatial clusters (*P* ≥ 0.28; Table S11).

Three classifiers and two time windows thus return the same answer (Figs. 8 and 9), but they are not three independent replications: Esri/IO and Dynamic World share Sentinel-2 imagery, and only GLAD, built on Landsat, is sensor-independent. The agreement shows that the result does not depend on a particular classifier or compositing scheme; it is weaker evidence against an error common to Sentinel-2. The GLAD interval is narrowest because five 30-m epochs do not resolve small built-up increments.

### 3.3 Other classes and the negative controls

Cropland and tree cover declined in both arms and every ring (roost units 0–5 km: cropland 58.4% to 50.7%, tree 11.2% to 8.9%; Table S6), with no significant cropland differential on any product before adjustment (*P* ≥ 0.15; Table S8). Tree cover is the one class on which products disagree in sign: GLAD (30 m) gives negative differentials in every ring (*P* ≥ 0.39), whereas Esri/IO gives positive ones (+0.0572, +0.0467 and +0.0315; *P* = 0.26, 0.10 and 0.22) and Dynamic World small positive or near-zero ones; none is significant. We attribute this to resolution. Trees outside forests made up 54% of Bangladesh’s tree canopy in 2000 (Potapov et al., 2017), and 10-m mapping found 31% more of them than that 30-m estimate (Thomas et al., 2021); the coarse product therefore overstates tree loss where roost habitat is fragmented homestead canopy.

Open water passed on all three products before adjustment (*P* = 0.77, 0.85 and 0.81 on Esri/IO; 0.55, 0.25 and 0.45 on GLAD; 0.15, 0.033 and 0.66 on Dynamic World, where the single nominal exceedance does not survive correction for multiple tests) and on every product after it (minimum *P* = 0.23; Table S4). Short vegetation did not pass: before adjustment three of nine tests fell below 0.05 and one (GLAD, 10–15 km, *P* = 0.0017) survived Bonferroni correction, and after adjustment all three GLAD rings (*P* = 0.001–0.004), Dynamic World at 5–10 km (*P* = 0.020) and Esri/IO at 10–15 km (*P* = 0.048) fell below 0.05, all negative. On GLAD, the pattern is mirrored by an adjusted cropland differential that is positive in every ring (*P* = 0.002–0.038), consistent with exchange between the two residual classes at 30 m rather than with a built-up effect, which remains null. Short vegetation is the marginal class that settlement expansion consumes first and is compositionally coupled to built-up cover, which in hindsight made it a poor negative control (Appendix S1); readers who regard it as valid should treat the GLAD replicate as having failed and weight the primary Esri/IO result accordingly.

### 3.4 Coverage and ancillary associations

Realized coverage in the original descriptive extraction ranged from 100% to below 1%, declining with distance from the roost, a pattern that can produce a spurious distance gradient, because the mosaic did not span peripheral rings and a national-border clip removed cross-border area (Fig. 2; Appendix S1, Fig. S1). Both annual-composite products are complete for every zone-year (Fig. 2, Table S9).

Sap-harvest waypoints were concentrated within roost neighborhoods (241 of 259 within 5 km). Colony size spanned 54 to 2,951 bats (median 603; Fig. 5, Table S5) and was unrelated to the built-up trend within 5 km (Spearman ρ = −0.21, *P* = 0.49) or the 2024 built-up level (ρ = −0.37, *P* = 0.22), including when restricted to the 10 censused roosts.

### 3.5 Land cover and the history of human cases

Roost-associated neighborhoods had substantially greater recorded Nipah case histories than their matched control neighborhoods: expected cases within 15 km were higher at the roost unit than at its controls in all 13 matched sets (median 6.4 versus 0.9; Table 4, Fig. S3). This is expected because roosts were surveyed in districts with known outbreaks, but it also means the comparison in Section 3.2 is between villages with heavy and light case histories whose built-up trends did not differ.

**Table 4.** Exploratory comparisons of land cover with the history of human Nipah cases within 15 km of each site (expected cases, 2001–2025). Land cover is for the 0–15 km disc on Esri/IO unless stated. *P* values are from permutation tests (asymptotic for correlations across 65 sites), unadjusted for multiplicity; pp, percentage points. Every comparison is in Table S13.

| Comparison | Units | Estimate | *P* |
|---|---|---|---|
| Case history, roost units versus matched controls | 13 sets | Median 6.4 versus 0.9 expected cases; roost higher in 13/13 sets | < 0.001 |
| Built-up level (2017) versus case history | 65 sites | ρ = −0.09 | 0.47 |
| Built-up trend (2017–2024) versus case history | 65 sites | ρ = −0.05 | 0.67 |
| Built-up trend versus case history, within matched sets | 50 controls | +0.02 pp per year per doubling of cases | 0.78 |
| Cropland trend versus case history, within matched sets | 50 controls | −0.22 pp per year per doubling of cases | 0.002 |
| Tree trend versus case history, within matched sets | 50 controls | +0.11 pp per year per doubling of cases | 0.15 |
| Five-year built-up change, intervals with versus without cases (GLAD) | 260 site-intervals | −0.37 pp per five years | 0.017 |
| Five-year built-up change per doubling of cases (GLAD) | 260 site-intervals | −0.06 pp per five years | 0.56 |
| Five-year built-up change in the interval before cases (GLAD) | 260 site-intervals | −0.03 pp per five years | 0.86 |
| Differential built-up trend versus roost case history (0–5 km) | 13 sets | ρ = +0.48 | 0.095 |

Land cover did not track case history. Across the 65 sites, neither the level nor the trend of built-up or tree cover within 15 km was related to case history, either across all sites or within matched sets (*P* ≥ 0.15; Table S13). Cropland was the exception: it declined faster at controls with heavier case history on Esri/IO and GLAD (*P* = 0.002 and 0.02) but not Dynamic World (*P* = 0.42). Stratifying by period gave the same answer. Built-up cover did not expand faster in five-year intervals with nearby cases than in the same site’s other intervals; the estimate was negative and nominally significant only with case history coded as an indicator (Table 4), and change in the interval before cases was unrelated.

The set-level differential trend tended to be more positive where the roost’s case history was heavier (Table 4): contrasts averaged +0.023 logit units per year at the four south-central units (40–44 expected cases) and −0.012 at the nine northwestern units (2–9), a difference that was not significant on Esri/IO (*P* = 0.16–0.41) but was on Dynamic World and in the outer rings on GLAD (*P* ≤ 0.02; Table S13). Case history and region coincide in the roost arm and the south-central rings overlap, so these data cannot separate the two.

## 4 DISCUSSION

### 4.1 Regional rather than roost-specific settlement expansion

Built-up expansion around Bangladeshi flying-fox roosts, although rapid and unanimous, is not distinguishable from expansion around comparable villages without roosts, and it shows no local gradient out to 15 km. Settlement is expanding around roosts, but the data do not support a roost-specific effect. Under a roost-specific model, risk would concentrate where colonies sit and rise fastest at the leading edge of settlement, and mitigation should target the fastest-changing roosts. Under the model these data support, the rate of settlement expansion around colonies reflects regional trends: villages across the Nipah belt are densifying at broadly the same pace, and colonies are embedded within that process rather than singled out by it. If exposure follows settlement, it would scale with the number of colony–household pairs and with sap-harvesting practice rather than with a roost’s position on a development gradient—a hypothesis these land-cover data motivate but cannot test.

This result is consistent with what is known about roost ecology. *Pteropus medius* already roosts in village and homestead trees (Hahn, Epstein, et al., 2014), so colonies are already located within settled areas rather than at an expanding settlement edge. Once population density, road access, pre-period growth, and agro-ecological setting are accounted for, villages with roosts change much like villages without them. This also has implications for the geography of spillover: if land-cover change around roosts mirrors that around villages without roosts, landscape change alone is unlikely to explain why cases cluster in the Nipah belt rather than in other urbanizing regions where flying foxes also roost. The case record points the same way: roost neighborhoods had recorded about seven times as many cases as control neighborhoods with the same settlement trends, and built-up level and trend did not vary with case history (Section 3.5). That concentration more plausibly reflects where bat visitation, sap harvesting and raw-sap consumption coincide (Luby et al., 2009), a comparison that a control arm drawn from outside the belt could test directly.

### 4.2 Implications for management

If risk were driven by roost-specific encroachment, the management response would be spatial: identify the fastest-changing colonies and focus effort there. Our results do not support that prioritization. They are more consistent with measures that operate wherever the sap-harvest interface exists — physical barriers on tapped date palms, behavioral intervention around raw-sap consumption (Nahar et al., 2017) and harvest-season surveillance — allocated by colony–household proximity and sap-harvesting intensity rather than by the local rate of built-up expansion. This study evaluates none of these measures; their effectiveness rests on separate evidence. Roost protection remains justified on conservation grounds, but these data give no reason to expect that slowing settlement around particular roosts would reduce spillover relative to elsewhere in the belt.

### 4.3 What a null of this size can and cannot exclude

The intervals are wide. On Esri/IO the 95% interval at 0–5 km spans −0.0264 to +0.0230 logit units per year, which at the 2017 roost composition (21.0% built-up; marginal factor *p*(1 − *p*) = 0.166) corresponds to −0.44 to +0.38 percentage points per year; after adjustment it is −0.27 to +0.43, and with overlapping units thinned to nine it widens to about ±0.6. We can therefore exclude a roost-specific excess larger than roughly 0.4 percentage points per year, but not a smaller one. The crude difference between arm medians at 0–5 km (+0.18 percentage points per year) falls inside that interval; it pools sites with different baseline compositions, whereas the matched contrast compares each roost only with villages matched to it. Compared with a preliminary nine-set analysis, enlarging the design to 13 sets did not narrow the interval because the added roosts are more heterogeneous, but it moved every unadjusted 0–5 km estimate to the same side of zero. We therefore state the finding as an absence of detectable roost specificity, not proof of its absence; a study with more roosts could resolve an effect this one cannot.

### 4.4 Limitations

The 13 units are geographically clustered, and many of their rings overlap, so they carry fewer than 13 independent observations, although the null held on nine units with minimal overlap (Table S11). The exact stratum also differs across sets (seven at the agro-ecological zone level, six at the urban-core level), which weakens comparability in the coarser sets (Table S3). Balance was incomplete because the 15-km separation rule constrained the donor pool; adjustment for the imbalanced covariates (Rosenbaum, 2002; Zeldow & Hatfield, 2021) left the result unchanged but can address only measured covariates. The donor frame is OpenStreetMap settlement points, whose completeness in rural Bangladesh is uncharacterized, and the roosts were reached by road in a single campaign, so the sample is shaped by accessibility, itself plausibly correlated with settlement dynamics.

The outcome is a hard-classified fraction from global products with no published accuracy assessment for Bangladesh. Two of the three share Sentinel-2; class confusion affects flooded vegetation versus water and cropland versus rangeland (Venter et al., 2022), and Esri/IO shows a 2022–2024 discontinuity, which is why trends were fitted across the full series. Net compositional change cannot distinguish gross exchange from stasis (Olofsson et al., 2014), and configuration metrics central to the bat-stress hypothesis are absent. Finally, the design tests a land-cover mechanism, not a spillover mechanism: a built-up pixel records constructed surface, not households, date palm density, sap tapping or raw-sap consumption, and we have no viral, serological or behavioral data linking these trends to transmission. The case comparisons share this limit and add their own: cases are located only to upazila, include person-to-person transmission (Nikolay et al., 2019), and were compared post hoc at roosts surveyed where outbreaks were known. The more positive differential trends at the south-central units are a hypothesis for a larger sample.

### 4.5 Implications for research

Three general lessons follow. First, landscape studies of spillover should compare reservoir sites with matched controls chosen based on drivers of change rather than their level; without a control arm, the unanimous result reported here would have been read as encroachment. Second, zonal extractions should report realized coverage per zone, convert nested buffers to disjoint rings, avoid clipping to political borders that the ecological process ignores, and prefer annual-composite products where a coverage denominator matters (Appendix S1). Third, the main limitation here is the number of matched sets. Systematic remote detection of candidate roost trees, which are resolvable at meter-scale resolution, could convert an accessibility-biased sample into a probability sample; date palms, whose 4–8 m crowns span only one to three 3-m pixels and could not be distinguished from surrounding canopy in a pilot, will require sub-meter imagery or drone survey. Weighting the interface by colony size, a locally trained land-cover legend that counts homestead groves as trees, and serological or excretion data linked to harvest-season exposure would each address a step this study cannot.

## ACKNOWLEDGEMENTS

We thank the Bangladesh Forest Department, Institute of Epidemiology, Disease Control and Research, Chattogram Veterinary and Animal Sciences University and the University of Rajshahi, and the wildlife volunteers who helped us, particularly Mr Monsurul Islam, for serving as our local guide. This study was funded by the National Research, Development and Innovation Fund of Hungary – Grant details: Strengthening of Regional Research Infrastructure, Capacity Building and Pandemic Preparedness (2024-1.2.3-HU-RIZONT-2024-00041).

## AUTHOR CONTRIBUTIONS

Johnny A. Uelmen Jr. conceived the study, designed the matched-control methodology, performed the matched-control analysis and multi-product replication, and led manuscript revision. Chloe Tobin-Dowland conducted the original land-cover extraction and first analysis and drafted the initial manuscript. Zsófia Lanszki, Shahneaz Ali Khan, Nitish Debnath, Sharmin Chowdhury, Md Nurul Islam, and Gábor Kemenesi collected the field data, including roost georeferencing, sap-harvest waypoints, and thermal-drone surveys. Arianna Barbosa and Madison Griepentrog analyzed water bodies’ and date palm sap trees’ proximities to roost sites. Samir Das provided police-station coordinates used to validate the case geocoding. Mahbubur Rahman and Mahmudur Rahman provided the IEDCR case data and epidemiological interpretation. Simrik Bhandari, Sazeda Akter, Abdulla Al Mamun Bhuyan and Md. Jahidul Kabir contributed to data collection and interpretation. All authors contributed critically to the drafts and gave final approval for publication.

## Statement on inclusion

Our study brings together authors from Bangladesh, Hungary, India and the USA, including scientists based in Bangladesh, where the study was carried out. Bangladesh-based authors participated in field data collection and interpreted the results in the national context, and literature by scientists working in Bangladesh was cited throughout.

## DATA AVAILABILITY STATEMENT

Derived land-cover compositions, matched-set assignments, site-level slopes, and all analysis code will be deposited in Dryad on acceptance. Roost locations are provided rounded to 0.02° (∼2 km) to protect colonies from disturbance. Upazila-level Nipah case data belongs to IEDCR and are available from IEDCR subject to its data-sharing permission. Source data are publicly available: Esri/Impact Observatory Annual LULC, Google Dynamic World and GLAD GLCLU (CC-BY-4.0); GHSL R2023A; JRC Global Surface Water v1.4; Copernicus GLO-30 DEM; OpenStreetMap via Geofabrik (ODbL 1.0; dated extracts recorded in the code); and geoBoundaries (ADM2/ADM3 CC-BY-3.0-IGO).

