## Appendix S1 (Supporting Information) for "Settlement expansion around *Pteropus medius* roosts in Bangladesh tracks the regional baseline: a matched-control analysis of land-cover change and Nipah virus spillover risk"

### Appendix S1. Supplementary methods and results

#### *S1.1 Nomenclature*

We follow current taxonomy in using *Pteropus medius* Temminck, 1825 for the Indian flying fox (Mlíkovský, 2012). Much of the cited literature, including the roost-ecology studies most directly relevant here (Hahn, Epstein, et al., 2014; Hahn, Gurley, et al., 2014; Kumar & Elangovan, 2019), uses the junior synonym *P. giganteus*; those titles are reproduced verbatim in the reference list.

#### *S1.2 Roost geometry*

Roost coordinates were taken from the roosting-tree feature class of the field geodatabase and cross-checked against thermal-drone flight centroids; all 14 centroids fell within 200 m of a roost vertex (median 26 m). Annuli were measured in an Albers equal-area projection (standard parallels 23° N and 25.5° N, central meridian 90° E); every annulus fell within 0.01% of its ideal area (78.54, 235.62 and 392.70 $km^2$). Nested buffers are not independent — the 15-km buffer contains the 5-km buffer — so a nested analysis reports an apparent distance signal whenever the innermost zone differs from its surroundings, simply because the inner zone is re-counted in every larger buffer. After R10 and R11 were merged, 11 of the 78 pairs of roost units still had overlapping 0–5 km rings: six pairs shared 33–71% of a ring (R04–R05, R09–R11, R06–R07, R11–R12, R09–R12 and R07–R08) and five shared 1.5–13% (Table S10). Linked by overlap, the units form five spatial clusters (R00, R02, R04 and R05; R01; R03; R06–R08; R09 and R11–R13). Overlapping rings measure partly the same landscape, so the 13 set contrasts are not independent. Table S11 therefore repeats every test on nine units that share less than 5% of any ring (R00–R04, R06, R08, R09 and R13; within each cluster the largest subset with pairwise overlap below 10% was kept, with ties resolved in favor of the unit with more controls) and on contrasts averaged within the five clusters.

#### ***S1.3 Tile-boundary handling and the abandoned 100-m extension***

Esri/IO is distributed as MGRS tiles with NoData outside each cell, and the four tiles covering this study area lie in two UTM zones (45Q/45R in EPSG:32645; 46Q/46R in EPSG:32646). Ten sites lie south of the 24° N band boundary and 36 ° N of it; three have 15-km zones crossing it, and six have zones crossing the 90° E zone boundary. A zone straddling a boundary returns approximately 87% of its area from one tile alone — a value that would pass a 60% coverage filter without being flagged. We therefore never mosaicked these rasters: we reprojected zone polygons into each tile’s coordinate reference system, accumulated pixel counts across tiles, and applied the completeness assertion afterward. Dynamic World’s annual mode, over approximately 290 scenes per year, filled cloud gaps at these zone sizes, so its per-scene architecture did not, in practice, degrade coverage for annuli of 78–393 $km^2$.

An attempt to extend the record to 2015–2016 using Copernicus Global Land Cover 100 m (Buchhorn et al., 2020) was abandoned: the implied cell size differs by a factor of approximately 110, the legend requires a lossy remapping, and cross-product comparison of 10-m and 100-m products produces class-specific bias that is not constant in time (Olofsson et al., 2014; Venter et al., 2022). Splicing them would introduce a step change at the 2016/2017 boundary indistinguishable from real change.

#### ***S1.4 Donor frame and covariate construction***

Of 28,680 OpenStreetMap village and hamlet points, 2,904 fell inside the 43 donor districts and ≥15 km from every roost. A systematic 5-km grid was evaluated first and rejected: grid nodes sit in farmland, with a mean distance to the nearest road of 1,372 m against 99 m at roosts (standardized mean difference −1.79), giving essentially no common support with the treated units. This choice defines the estimand and should be read as part of it.

Point-to-feature distances were not matched on. Distance to road measured from the site point is not comparable between arms because the point types are defined by different conventions: a field-GPS fix on a roost tree, which in these villages stands beside a lane, versus an OpenStreetMap village label at a nominal center. Measured across three frames, mean distance to the nearest road is 206 m at roost trees, 727 m at village labels and 1,372 m at grid nodes — a monotone ordering that tracks point-placement convention rather than road provision. Both distance covariates were therefore replaced by their mean over the 5-km covariate buffer, which is invariant to where inside a settlement the point was placed and consistent with every other covariate being a buffer aggregate. The paved-road layer combined OpenStreetMap extracts for Bangladesh and the India Eastern Zone, so that roads across the border were not lost.

#### ***S1.5 The stratum fallback ladder***

Because controls must be ≥15 km from every roost, most villages in the six roost-containing districts are excluded, leaving only 2–58 candidates per roost at district × urban-core level, of which 0–4 fall within the caliper. This was not a common-support problem: ignoring the stratum, every roost had 78–1,421 candidates within Mahalanobis distance 3 and a nearest match at distance 0.38–1.58 (Fig. 4, Table S2). We therefore required a workable pool rather than merely a non-empty one, falling back through progressively coarser strata — district × urban-core, then agro-ecological zone × urban-core, then urban-core alone, then unrestricted — and recording the level used for each roost.

A stratum level qualifies only if it yields at least $k$ candidates that pass both the caliper and the separation rule. Testing the size of the stratum before applying the caliper is not equivalent: an earlier specification that required merely 20 candidates per stratum discarded five roosts, including one with 1,421 candidates within Mahalanobis distance 3 and a nearest match at 0.38 — the best common support of any roost in the study. Roosts were processed most-constrained-first, because every accepted control blocks a further disc under the separation rule, so processing order otherwise determines which roosts are left with nothing. Four sets received fewer than five controls (two with one, one with two and one with three) because no further candidate met both the caliper and the separation rule.

#### ***S1.6 Colony counts***

Bats were detected in side-by-side thermal and RGB video using a supervised object-detection workflow and tracked across frames to yield unique-individual counts per flight. Three handling rules materially affect the counts and are stated because each could otherwise inflate them.

*Duplicate correction.* Where a flight completed more than one orbit of a roost, later laps largely re-count the same animals: direct testing of cross-lap identity reuse found only 0–5% of individuals retained across laps, so tracked identity does not survive a multi-minute orbit in which the animal leaves frame and is re-approached. Counts are therefore restricted to bats first seen on lap 1 wherever a lap structure could be resolved. Ten roosts have such a duplicate-corrected census; four (R09, R10, R11 and R13, covered by three flights) have flights whose telemetry did not support lap resolution and are reported as uncorrected detections, which are upper bounds and are not pooled with the censused values.

*Repeat surveys are not additive.* Three roosts were flown two or three times. These are repeat observations of one colony, so the per-roost value is the maximum across surveys, never the sum.

*Flight-to-roost assignment.* A flight is credited to a roost only if it passed within 600 m, a threshold set from the survey geometry — measured orbit radii range from a few tens of meters to 143 m. Median assignment distance is 27 m. Assignment is many-to-many rather than nearest-only, because roosts R10 and R11 lie 517 m apart and a single flight covered both; a nearest-only rule would credit the entire colony to one and record the other as never surveyed.

Because the survey is a single 11-day campaign, these counts characterize relative colony size at one point in time and cannot support inference about colony trajectory, nutritional stress or viral excretion.

#### ***S1.7 Ancillary layers***

*Date palm sap harvesting.* We recovered 261 waypoints from the field geodatabase; we removed two test points recorded outside Bangladesh, leaving 259, of which 241 fall within 5 km of a roost.

*Human cases.* A national line list of 347 laboratory-confirmed and epidemiologically linked Nipah cases with 235 deaths (crude case fatality 67.7%), spanning 2001–2025, was geocoded to upazila, placing 321 of 347 cases (92.5%) in 85 distinct upazilas (Section S1.12).

*Colony size and land cover.* Across the 13 roosts with both a colony count and a land-cover trend, colony size was unrelated to the built-up trend within 5 km (Spearman $\rho = -0.21$, $P = 0.49$) and to the 2024 built-up level ($\rho = -0.37$, $P = 0.22$). Restricting to the 10 roosts with a duplicate-corrected census weakened both further ($\rho = -0.13$, $P = 0.73$; $\rho = -0.21$, $P = 0.56$). The sign is negative throughout — if anything, the largest colonies occupy the less built-up neighborhoods — but no association approaches significance. With 13 roosts, only very large effects are detectable, and the case record (2001–2025) does not overlap the colony survey temporally.

#### ***S1.8 Coverage in the original descriptive extraction***

Realized coverage in the original extraction ranged from 100% to below 1% and was strongly roost-specific, with loss increasing with distance from the roost (Fig. 2). In 30 of 140 roost-years the observed area inside a larger nested buffer was smaller than inside the buffer it contains — a geometric impossibility that identifies the loss unambiguously as missing raster rather than landscape variation. The loss arose from a mosaic that did not extend to the full 15-km extent of peripheral roosts and from a clip to the Bangladesh national boundary that removed the cross-border area. The border clip is also a conceptual error: flying foxes with foraging ranges of tens of kilometers (Roberts et al., 2012; Giles et al., 2018; Welbergen et al., 2020) are not constrained by national borders. Coverage was stable within a zone across years (maximum coefficient of variation 0.79%), so compositional trends within a zone remain interpretable under partial coverage, but absolute areas are not comparable between zones, and any statistic summing area across zones is dominated by how much data each zone retained. Figs. S1 and S2 show the maps made from that extraction; the border clip is visible in Fig. S1 where the buffers of the northwestern roosts cross into India, beyond which no land cover was classified.

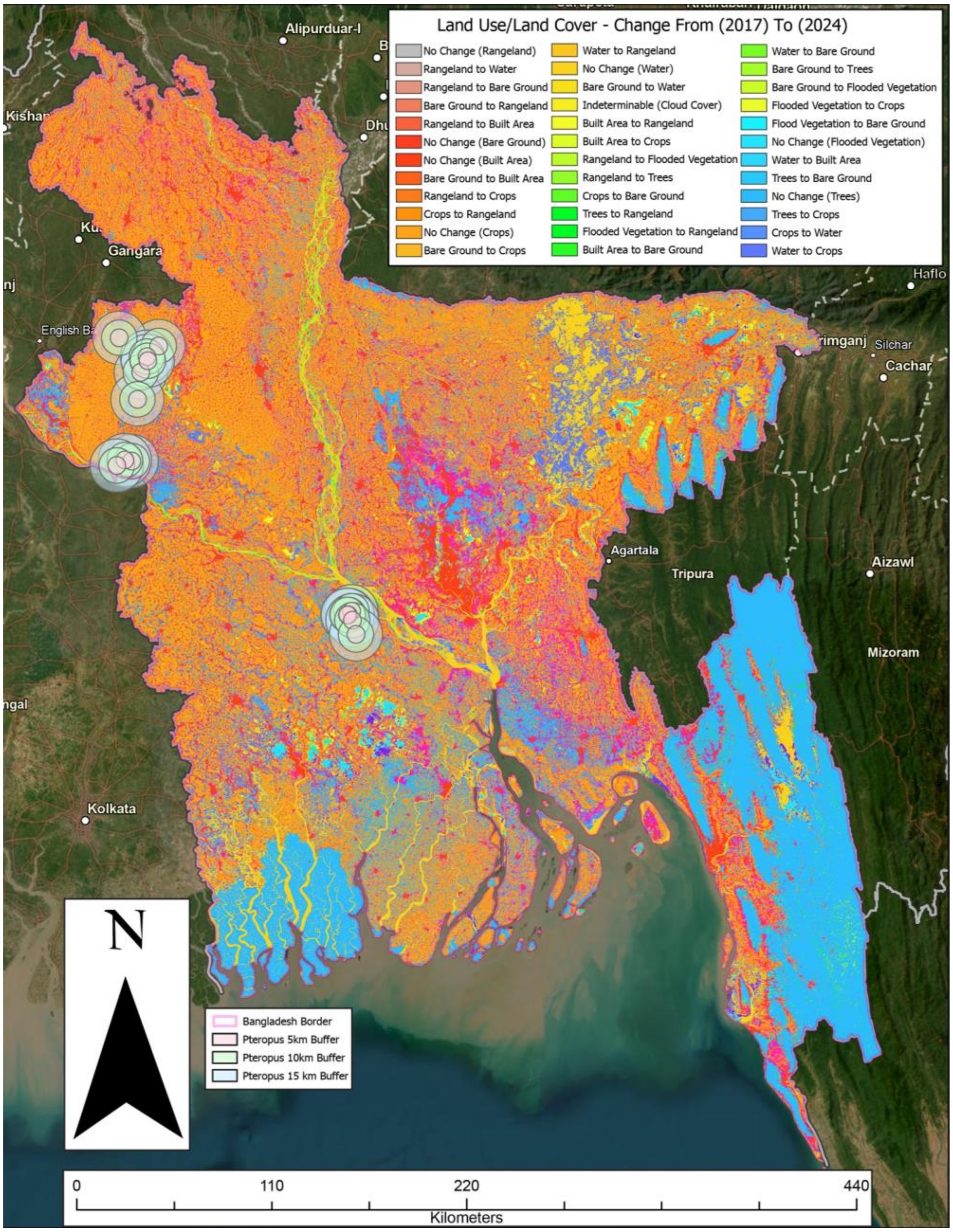


**Figure S1.** High-resolution land-cover change across Bangladesh, 2017–2024. Each 10-m pixel is colored by its class in 2017 and its class in 2024 (Esri/Impact Observatory, Sentinel-2); “No Change” marks pixels in the same class in both years, and “Indeterminable” marks cloud cover. Circles are the 5-, 10- and 15-km buffers around the 14 roosts. The map was made in the original descriptive extraction (Section S1.8) and is not used in any analysis. The classified surface ends at the national border, so buffers that cross into India carry no land-cover data beyond it.

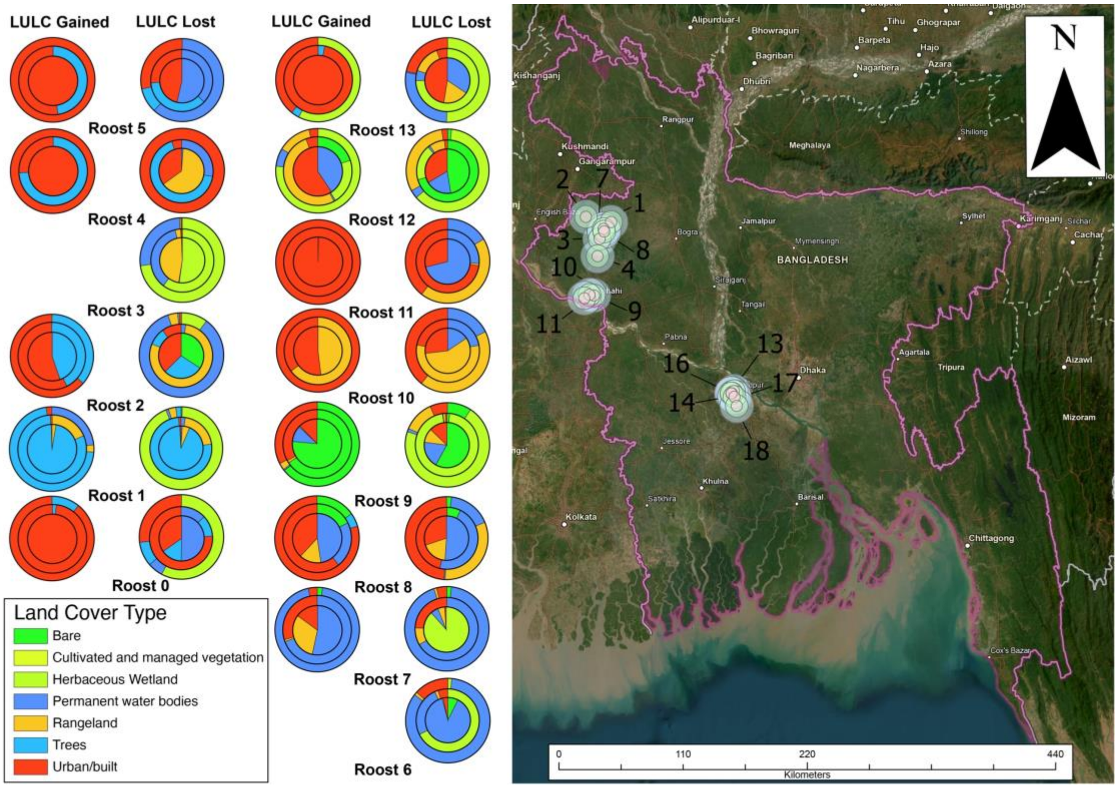


**Figure S2.** Land cover gained and lost between 2017 and 2024 within each roost’s buffers, as summarized in the original descriptive extraction (Section S1.8); these summaries are not used in any analysis. For each roost, the left pie chart shows the classes that gained area and the right pie chart the classes that lost area; concentric rings are the three buffers. Pie charts are labeled by roost number (0–13 correspond to R00–R13); the numbers on the map (1–18) are field-survey labels. Shares are of observed area only, which falls well below the true buffer area for many roosts (Fig. 2).

#### ***S1.9 Short vegetation as a negative control***

Of nine unadjusted short-vegetation tests, three fall below 0.05 ($P = 0.016$ and 0.0017 at 0–5 and 10–15 km on GLAD, $P = 0.012$ at 5–10 km on Dynamic World; Esri/IO at 10–15 km $P = 0.065$), and one — GLAD at 10–15 km — survives Bonferroni correction for six placebo tests per product ($\alpha = 0.0083$). By contrast, of nine open-water tests, only one falls below 0.05 (Dynamic World at 5–10 km, $P = 0.033$), and none survives correction, as chance alone would produce. We report this failure rather than removing the class, and we flag that the following reasoning is post hoc. Land-cover proportions are compositional and sum to one. Short or herbaceous vegetation is the marginal, residual class in this landscape — fallow, verge and unmanaged ground — and it is precisely what settlement expansion consumes first. A negative-control class must be mechanistically independent of the treatment and compositionally uncoupled from the outcome; short vegetation satisfies the first condition and fails the second. Open water, whose dynamics in this delta are governed by hydrology and aquaculture rather than by construction, satisfies both and is the more defensible negative control. The failure is concentrated on the coarser product, consistent with the tree/short-vegetation confusion known to affect 30-m classification in fragmented homestead landscapes. After covariance adjustment, the GLAD short-vegetation signal is mirrored by a positive cropland differential, consistent with exchange between the two residual classes at 30 m.

#### ***S1.10 Lessons for zonal-statistics landscape epidemiology***

Zonal statistics over buffers return a value whenever any pixels intersect the zone, and standard workflows do not flag cases, such as a 707 $km^2$ buffer that returned data for only 1.4 $km^2$ of its area. When the missing fraction varies systematically with the covariate under study — here, distance from the roost — the result is not noise but bias with a plausible direction. Similar problems arose during data download in this study. A built-up and population dataset failed to download without returning an error, and a request for a regional road extract that did not exist returned a web page that was accepted as a valid file, which would have removed the Indian road network from a matching covariate. Had these not been detected, the analysis would have produced plausible-looking results from missing data. We recommend that any published zonal extraction report realize coverage per zone; that annual-composite products be preferred to per-scene products where a coverage denominator matters; that tiled products be verified for completeness across tile boundaries before mosaicking, using an assertion rather than a threshold; that nested buffers be converted to disjoint annuli before any distance claim; that analysis extents not be clipped to political boundaries when the ecological process ignores them; and that data downloads be checked for completeness rather than assumed to have succeeded.

#### ***S1.11 Further research directions***

*More roosts, found systematically.* The fourteen roosts surveyed here were reached by road during a single campaign — a sample shaped by accessibility, which is itself correlated with the settlement variables under study. Colonies of *P. medius* occupy large-crowned trees that are individually resolvable at meter-scale resolution, so a supervised model detecting candidate roost trees from ~3-m PlanetScope imagery across the Nipah belt, validated against georeferenced roosts, could convert the present sample into a probability sample, permit stratification on landscape covariates before field effort is spent, and raise the number of matched sets by an order of magnitude. Date palms are a different matter: their 4–8 m crowns span only one to three PlanetScope pixels and, in a pilot against drone-located palms, could not be distinguished from surrounding canopy, so mapping them will require sub-meter imagery or drone survey. The NICFI program that formerly provided free tropical Planet basemaps ended in early 2025, so countrywide PlanetScope coverage now requires commercial licensing or an agency allocation such as NASA’s Commercial SmallSat Data Acquisition program, whose license terms do not permit redistribution of the imagery.

*A spillover mechanism.* A within-roost temporal design linking sap-harvest-season interface exposure to serological or excretion data would address the causal step this study does not: from landscape to transmission.

*A locally trained land-cover legend.* Classifying a gap-free 10-m embedding product with training data collected in Bangladesh would let “tree” include homestead groves rather than rely on a global definition; the class on which the products disagree in sign matters most for roost habitat.

*Colony size as an exposure weight.* With colony counts available for all 14 roosts and spanning two orders of magnitude, a larger roost sample would permit the interface to be weighted by colony size rather than treating every roost as an equivalent unit of exposure.

#### *S1.12 Human case history and land cover*

*Geocoding.* Each of the 544 upazila polygons (geoBoundaries ADM3) was assigned to its district by point-on-surface, because upazila names are not unique nationally, and every upazila name in the line list was resolved within its district through an explicit alias table rather than by fuzzy matching. Of 154 district–upazila–year records (347 cases), 136 records (321 cases) were placed in 85 upazilas (133 upazila-years). Eighteen records (26 cases) were carried at district level only: the 2023–2025 records and one 2004 record give no upazila, one names a hospital rather than a residence, and one names an upazila that does not exist in the stated district. As an independent check, we overlaid police-station coordinates compiled separately for the same records (132 station-level points) on the upazila layer: 129 fell inside an upazila to which the line-list geocoding had assigned cases, and the other three lay within 1 km of one.

*Case history.* For each site and each of the three radii (10, 15 and 25 km), we computed the share of each case upazila’s 2015 population (Global Human Settlement Layer GHS-POP, 100 m) lying inside the disc and multiplied it by that upazila’s cases in each year, giving expected cases per site-year. We verified that every disc and every upazila used lay wholly within the two population tiles covering the study area. The 15-km disc (707 $km^2$) was primary because it bounds the land-cover analysis and is the smallest of the three that exceeds a typical upazila (median 238 $km^2$); finer distance bands are not supported by upazila-level locations. District-level records were excluded from the primary measure and, in a sensitivity analysis, spread over their district by population. Expected cases within 15 km correlated strongly with a simple count of station-level points within 15 km (Spearman $\rho = 0.82$ across the 65 sites).

*Tests.* (i) The roost-minus-control contrast in $\log_2(1 + \text{expected cases})$ was tested by permuting the roost label within matched sets (20,000 permutations, studentized statistic) and by an exact sign test. (ii) For each class (built-up, cropland and tree), product and support (0–5 km ring and 0–15 km disc), the level at the start of the series and the ordinary least squares trend were related to case history by Spearman correlation across all sites and across roost units, and among controls by regression on $\log_2(1 + \text{expected cases})$ with matched-set fixed effects, permuting case history within sets; the two sets with a single control are uninformative, leaving 50 controls. (iii) Set-level differential trends (Section 2.4 of the main text) were correlated with the roost unit’s case history, and the differential trend was re-estimated separately for the four south-central and nine northwestern units, with a permutation test of their difference. (iv) For period stratification, the change in class cover between consecutive GLAD epochs (2000–2005, 2005–2010, 2010–2015 and 2015–2020) was regressed on cases in the matching interval (2001–2005, 2006–2010, 2011–2015 and 2016–2020) with site and period fixed effects; the same model was fitted to annual Esri/IO change for 2018–2022, the years of that series with upazila-level records. Period labels of case history were permuted within site, with one permutation shared by all sites whose 15-km discs overlap (eight spatial blocks), so that neighboring sites with a common case history were not treated as independent. A second model related change to cases in the following interval, to ask whether change preceded cases. All $P$ values are two-sided permutation $P$ values unless stated, and none is adjusted for multiplicity.

*Results.* Table S12 gives the case history of every site, and Table S13 gives the history of every test (Fig. S3). Fifty-seven of 260 site-intervals had at least one expected case, and 27 sites had intervals of both kinds. The negative association between case intervals and built-up change (−0.37 percentage points per five years; $P = 0.017$) was similar at a threshold of 0.5 expected cases (−0.35; $P = 0.044$) and when district-level records were added ($P = 0.031$), but was absent at a threshold of two cases (+0.09; $P = 0.65$), per doubling of expected cases ($P = 0.56$), at 10 km ($P = 0.27$) or 25 km ($P = 0.11$), and in either arm alone (roost units $P = 0.21$; controls $P = 0.053$). Annual Esri/IO change for 2018–2022 offered only 10 site-years with at least one expected case and was uninformative ($P \geq 0.41$ for every class). Faster cropland decline among controls with heavier case history was present at all three radii on Esri/IO ($P = 0.002–0.04$) and on GLAD ($P = 0.02$), but not on Dynamic World ($P = 0.42$). Within the roost arm, case history separates the south-central units (40–44 expected cases) from the northwestern units (2–9) without overlap, so every correlation in that arm, including the strong ones (for example, 2017 built-up level, $\rho = -0.79$), is a contrast between two regions. The absence of a recorded case near a site is not evidence that no spillover occurred there; the line list records only detected cases, and 18 of 52 controls had fewer than 0.05 expected cases.

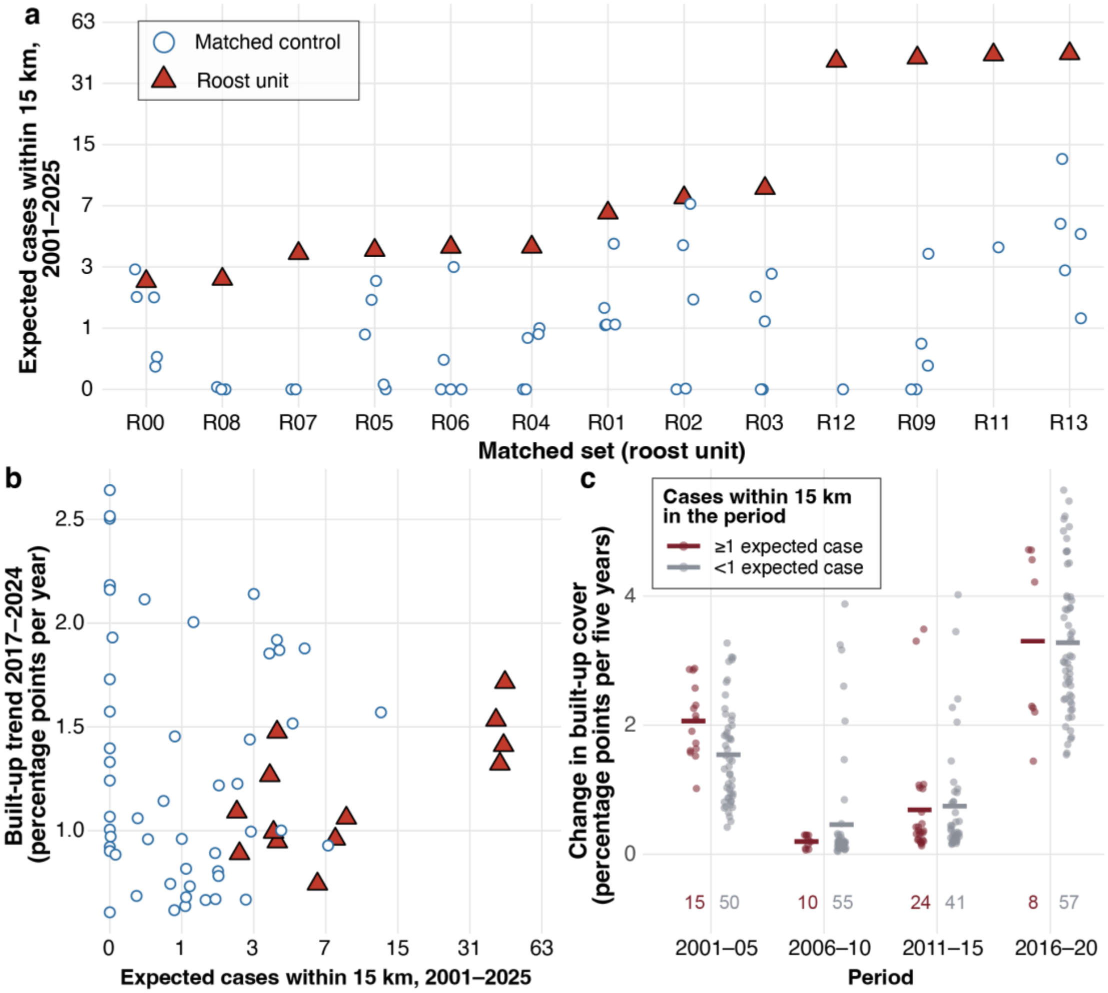


**Figure S3.** Land cover and the history of human Nipah cases. (a) Expected number of cases within 15 km, 2001–2025, for each roost unit (red triangles) and its matched control villages (open blue circles), by matched set, ordered by the roost unit’s value; the vertical axis is on a $\log_2(1 + x)$ scale. (b) Trend in built-up cover within 15 km, 2017–2024 (Esri/Impact Observatory), against expected cases for all 65 sites. (c) Change in built-up cover within 15 km over each five-year interval (GLAD, 2000–2020) for site-intervals with at least one expected case (dark red) and those with fewer (gray); horizontal bars are means, and numbers show the count of site-intervals. Expected cases are population-weighted allocations of upazila-level case counts; a value of zero means that no case was recorded nearby, not that none occurred.

#### ***References cited only in Appendix S1***


Buchhorn, M., Lesiv, M., Tsendbazar, N.-E., Herold, M., Bertels, L., & Smets, B. (2020). Copernicus Global Land Cover Layers — Collection 2. *Remote Sensing*, *12*(6), 1044. https://doi.org/10.3390/rs12061044

Giles, J. R., Eby, P., Parry, H., Peel, A. J., Plowright, R. K., Westcott, D. A., & McCallum, H. (2018). Environmental drivers of spatiotemporal foraging intensity in fruit bats and implications for Hendra virus ecology. *Scientific Reports*, *8*(1), 9555. https://doi.org/10.1038/s41598-018-27859-3

Roberts, B. J., Catterall, C. P., Eby, P., & Kanowski, J. (2012). Long-distance and frequent movements of the flying-fox Pteropus poliocephalus: Implications for management. *PLoS ONE*, *7*(8), e42532. https://doi.org/10.1371/journal.pone.0042532

Welbergen, J. A., Meade, J., Field, H. E., Edson, D., McMichael, L., Shoo, L. P., Praszczalek, J., Smith, C., & Martin, J. M. (2020). Extreme mobility of the world’s largest flying mammals creates key challenges for management and conservation. *BMC Biology*, *18*(1), 101. https://doi.org/10.1186/s12915-020-00829-w


### Supporting tables

Tables S1–S13 are provided in the accompanying workbook (Supplementary_Tables_S1-S13.xlsx), one table per sheet.

**Table S1.** Covariate balance before and after matching (standardized mean differences, roost units versus matched controls). ‘matched’ covariates entered the Mahalanobis distance; ‘diagnostic_only’ covariates were reported but not matched on.

**Table S2.** Common-support diagnostic computed before matching, ignoring stratum, caliper and separation rule: number of candidate settlements and the distribution of Mahalanobis distances to each roost.

**Table S3.** Matched sets: number of controls, mean and maximum Mahalanobis distance, and the exact stratum level at which each set was matched. The R11 set represents the merged R10/R11 roost unit.

**Table S4.** Covariance-adjusted randomization inference (Rosenbaum, 2002) and bias-corrected matching (Abadie & Imbens, 2011) for every class, ring, and product, with unadjusted estimates for comparison. Effects are roost-minus-control differences in the annual slope of logit(cover).

**Table S5.** Thermal-drone colony counts, August 2025, all 14 roosts. Coordinates are rounded to 0.02° (~2 km) to protect colonies; analyses used full-precision locations.

**Table S6.** Descriptive land-cover change for every class, distance ring and arm, Esri/IO and Dynamic World 10 m, 2017–2024.

**Table S7.** Year × distance-ring interaction tests in the roost arm, every class, Esri/IO and Dynamic World.

**Table S8.** Unadjusted matched-control differential trends for every class, ring, and product (randomization inference and exact sign test).

**Table S9.** Realized-coverage audit for the Esri/IO extraction, every zone-year by distance ring.

**Table S10.** Overlap of 0–5 km rings among the 13 roost units: every pair with a non-zero overlap, the distance between units and the percentage of a ring shared.

**Table S11.** Sensitivity of the matched-control differential trend to overlap between roost rings: nine units sharing less than 5% of any ring, and contrasts averaged within five spatial clusters, for every class, ring, and product (randomization inference and exact sign test). Compare with the 13-set results in Table S8.

**Table S12.** Case history of every site: population-weighted expected number of human Nipah cases (2001–2025) within 10, 15 and 25 km, the 15-km value with district-level records added, and the number of station-level case records within 15 km. Sites are identified by matched set and arm; no coordinates are given.

**Table S13.** Exploratory comparisons of land cover with case history: every test, with product, support, class, measure of case history, sample size, estimate, and permutation *P*-value. None are adjusted for multiplicity.
